# Normative Models for Brain Network Connectivity in Mental Disorders

**DOI:** 10.64898/2026.12.17.773813

**Authors:** F. Timm, M. Gruber, P. Rehm, H. Staub, S. Fischer, L. Krätzig, D. Schepers, M. Parto-Dezfouli, I. Libedinsky, N.R. Winter, M. Brenner, N. Opel, S. Edwin Thanarajah, T. Hahn, S. Meinert, K. Flinkenflügel, E.J. Leehr, A. Hildebrand, N. Melzer, J. Hubbert, J. Krieger, B. Straube, I. Nenadić, A. Jansen, A. Nostadt, C. Schmitter, J. Lepper, C. Köhler, J. Groß, T. Kircher, U. Dannlowski, A. Reif, M.P. van den Heuvel, J. Repple

## Abstract

**Importance:** Distinct neurobiological alterations may accompany the same psychiatric diagnosis (many-to-one), while similar alterations may accompany diverse clinical phenotypes (one-to-many). Normative modeling quantifies individual-level deviations from reference populations, enabling investigation of this many-to-many relationship beyond conventional group-level comparisons.

**Objective:** To investigate within-diagnosis heterogeneity in individual functional brain network deviations and their transdiagnostic symptom associations using normative modeling.

**Design:** Cross-sectional study using resting-state functional magnetic resonance imaging.

**Setting:** Multisite non-clinical dataset comprising 24 studies and an independent transdiagnostic cohort from the Marburg-Münster Affective Disorder Cohort Study.

**Participants:** The normative sample included 4,536 non-clinical individuals and the transdiagnostic cohort included 2,264 individuals.

**Exposures:** Psychiatric diagnoses (Structured Clinical Interview for DSM-IV-TR Axis I Disorders), symptom severity (Symptom-Checklist-90-Revised).

**Main Outcomes and Measures:** Individual deviations from normative functional connectivity within seven resting-state networks, quantified as continuous deviation scores and extreme deviations (|z| > 1.96); diagnostic group differences and transdiagnostic symptom associations.

**Results:** The normative sample included 4,536 individuals (mean [SD] age, 33.9 [22.8] years; 1,967 (43.4%) females). Of 2,264 Marburg-Münster Affective Disorder Cohort participants (mean [SD] age, 35.7 [13.1] years; 1,424 (62.9%) females), 100 non-clinical individuals were used for model adaptation and 2,164 were analyzed (928 non-clinical; 1,236 clinical). Individuals within the same diagnostic group exhibited extreme deviations in different networks. Extreme deviations occurred in 40.2% of non-clinical individuals and 39.4% to 49.6% of clinical groups, with higher rates in schizophrenia-spectrum disorder than in non-clinical individuals and major depressive disorder (p_FDR_ = .03). Group differences emerged in six of seven networks (ηp², 0.007-0.017). Schizophrenia-spectrum disorder showed higher default mode deviations (Hedges’ g, 0.35-0.53) and bipolar disorder lower dorsal attention deviations (Hedges’ g, 0.27-0.45) than all other groups. Lower somatomotor deviation scores were associated with greater severity across eight of nine transdiagnostic symptom dimensions (r, −0.10 to −0.05) and global symptom severity (r = −0.08). Deviation and raw scores yielded similar effect sizes.

**Conclusions and Relevance:** The observed many-to-many relationship between connectivity deviations and clinical phenotypes underscores the need to complement group-level comparisons with individual-level neurobiological characterizations. Normative modeling provides a framework for this shift by quantifying brain network alterations in clinical individuals.

**Key Points:** *Question:* How do individual deviations in brain network connectivity map onto psychiatric diagnoses and symptom dimensions?

*Findings:* In this cross-sectional study, normative models developed in 4,536 non-clinical individuals were applied to an independent, transdiagnostic cohort of 2,264 individuals. Individuals sharing a diagnosis exhibited deviations in different brain networks, while somatomotor network deviations were associated with eight of nine transdiagnostic symptom dimensions. Associations with clinical phenotypes were generally small.

*Meaning:* Distinct neurobiological alterations can accompany the same psychiatric diagnosis, while similar alterations can accompany diverse clinical symptoms (many-to-many relationship), underscoring the importance of characterizing neurobiology at the individual level.

## Introduction

Mental disorders are highly heterogeneous.^1^ Current diagnostic systems define disorders primarily based on symptoms rather than underlying pathophysiology.^2,3^ Because these criteria are polythetic and not biologically anchored, individuals with the same diagnosis can differ substantially in clinical and neurobiological presentation.^4^ This creates a many-to-many problem,^5^ where diverse neurobiological alterations map onto similar clinical phenotypes (many-to-one), while the same neurobiological alteration maps onto diverse clinical phenotypes (one-to-many). This leads to heterogeneity within and overlap across diagnostic groups, emphasizing the need for understanding the relation between pathophysiology and psychopathology of mental disorders.

This neurobiological and clinical heterogeneity challenges conventional case-control designs which collapse diverse patterns of brain alterations into group averages and thereby may obscure interindividual variability. These group-level estimates describe a statistical average patient, who in reality rarely, if ever, exists.^6–8^ Averaging over these diverse patterns of brain alteration leads to non-robust case-control differences with small effect sizes.^9^ Importantly, these findings do not suggest that neurobiological alterations in mental disorders are negligible, but that statistical frameworks are needed that explicitly model individual variation.

Normative modeling (NM) quantifies individual deviations from an estimated reference distribution.^6^ Specifically, NM estimates normative distributions of brain measures as a function of covariates, such as age and sex, in a large reference cohort, and quantifies each individual’s deviation from this expectation as a standardized deviation score. NM provides a reusable statistical framework for quantifying individual deviations in independent datasets. Thereby, NM aligns with transdiagnostic and dimensional approaches, such as Research Domain Criteria, which consider psychopathology in terms of deviations from normative functioning.^10^

Over the past decades, mental disorders have been increasingly conceptualized as brain circuit disorders.^10,11^ The functional connectome captures the coordinated organization of brain activity across distributed regions and is altered across mental disorders.^11^ Resting-state functional connectivity (FC) provides a measure of this intrinsic coordination^12,13^ and can be organized into reproducible large-scale resting-state networks (RSNs), including the visual, somatomotor, dorsal and ventral attention, limbic, frontoparietal, and default mode network.^14,15^ These RSNs support distinct cognitive and affective processes and may provide a clinically interpretable level of organization at which diverse focal alterations may converge to affect behavior and might result in clinical symptoms. Developing normative models of within-network FC and applying them to an independent transdiagnostic cohort may therefore enable phenotyping of subject-level deviations.

Previous studies support the clinical relevance of network-level and individualized measures of FC in mental health. Studies have identified psychiatric biotypes characterized by dysfunction in large-scale circuits.^16^ Individualized brain circuit profiles have been associated with symptomatology, cognitive performance, and treatment response across diagnostic boundaries, and have been used for patient stratification.^17–20^ However, these approaches have not been integrated into a formal NM framework providing a standardized reference for within-network FC and allowing the quantification of individual deviations in independent samples.

Here, we develop lifespan normative models of resting-state within-network FC across seven functional brain networks^14^ using a large multi-site reference cohort of 4,536 non-clinical individuals from 24 independent studies and apply these models to an independent transdiagnostic clinical cohort from the Marburg-Münster Affective Disorder Cohort Study (MACS; *N*=2,264).^21^ We derive subject-level deviation scores for each network and investigate the relationship between network deviations and clinical phenotypes by evaluating both binary extreme deviations (|z|>1.96) and continuous deviation scores against categorical diagnoses and dimensions of psychopathology.

## Methods

### Study Design

This study includes two independent cohorts. The first is a large, multi-site dataset comprising 13,071 individuals from 24 independent datasets.^22^ We excluded individuals with clinical conditions and the MACS sample, resulting in a reference cohort of 5,154 individuals for model training and evaluation.

The second cohort, the MACS, is a transdiagnostic clinical sample comprising 2,974 individuals with and without mental disorders which was used for model adaptation, evaluation, and all downstream analyses.

For detailed study descriptions see eMethods 1.

### Participants

The reference cohort comprised resting-state functional magnetic resonance imaging (rs-fMRI) data from 5,154 individuals across 24 independent studies and 109 scanner sites. After quality control, outlier analyses, and exclusion of small sites (eMethods 2, eFigure 1), the analytical sample comprised 4,536 individuals from 24 datasets and 89 scanner sites, aged 5-95 years (Age, mean (SD), 33.9 (22.8) years; 1,967 (43.4%) females; Table 1).

**Table 1.** Demographic Characteristics of the Reference and MACS Cohort.

| **A. Reference Cohort** |  |  |  |  |
| **Characteristic** | **All** | **Training** | **Test** |  |
|---|---|---|---|---|
| **N** | 4,536 | 3,628 | 908 |  |
| **Age, mean (SD), y** | 33.9 (22.8) | 33.9 (22.7) | 34.2 (22.9) |  |
| **Age range** | 5-95 | 5-95 | 6-88 |  |
| **Females, No. (%)** | 1,967 (43.4%) | 1,573 (43.4%) | 394 (43.4%) |  |
| **Datasets, No.** | 24 | 24 | 24 |  |
| **Sites, No.** | 89 | 89 | 89 |  |
| **Groups (n)** |  |  |  |  |
| non-clinical | 4,536 | 3,628 | 908 |  |
| **B. MACS Cohort** |  |  |  |  |
| **Characteristic** | **All** | **Adaptation** | **Evaluation** | **Clinical** |
|  |  | Non-clinical |  |  |
| **N** | 2,264 | 100 | 928 | 1,236 |
| **Age, mean (SD), y** | 35.7 (13.1) | 34.8 (13.2) | 35.0 (13.4) | 36.2 (12.9) |
| **Age range** | 18-65 | 18-62 | 18-65 | 18-65 |
| **Females, No. (%)** | 1,424 (62.9%) | 64 (64.0%) | 594 (64.0%) | 766 (62.0%) |
| **Datasets, No.** | 2 | 2 | 2 | 2 |
| **Sites, No.** | 3 | 3 | 3 | 3 |
| **Groups (n)** |  |  |  |  |
| non-clinical | 1,028 | 100 | 928 | 0 |
| clinical | 1,236 | 0 | 0 | 1,236 |
| MDD | 736 |  |  | 736 |
| ANX+MDD | 230 |  |  | 230 |
| BD | 137 |  |  | 137 |
| SSD | 133 |  |  | 133 |

*Note. The reference cohort was divided into a training sample (80%) for model development and test sample (20%) for model evaluation. The MACS cohort was divided into an adaptation sample, comprising 100 non-clinical individuals used to adapt the models to study-specific characteristics, an evaluation sample comprising the remaining non-clinical individuals for model evaluation and a clinical sample comprising all individuals with any psychiatric diagnosis (MDD, ANX + MDD, BD, or SSD).*
*Abbreviations: SD = standard deviation; MACS = Marburg-Münster Affective Disorders Cohort Study; non-clinical = individuals without mental disorders; clinical = individuals with mental disorders; MDD = major depressive disorder; ANX+MDD = anxiety disorder with comorbid MDD; BD = bipolar disorder; SSD = schizophrenia spectrum disorder.*

The MACS cohort comprised rs-fMRI data of 2,974 individuals, acquired in two sites with three different scanner configurations.^23^ After data cleaning, quality control, and outlier analysis (eMethods 3, eFigure 2), the analytical sample included 2,264 individuals aged 18 to 65 years (age, mean (SD), 35.7 (13.1) years, 1,424 (62.9%) females) of whom 1,028 had no current or past mental disorder (non-clinical) and 1,236 had mental disorders (clinical; major depressive disorder (MDD), anxiety disorder with comorbid MDD, bipolar disorder (BD), and schizophrenia-spectrum disorder (SSD)) (Table 1). Clinical characteristics are detailed in eTable 1. Exclusion criteria are summarized in eMethods 4.

All studies were approved by local ethics committees and provided written informed consent.

### Clinical Assessments

In the MACS, past or current mental disorders were assessed using the Structured Clinical Interview for DSM-IV-TR Axis I Disorders.^24^ Psychological distress over the past four weeks was evaluated using the Symptom Checklist-90-Revised (SCL-90-R), a 90-item self-report inventory covering a broad range of psychiatric symptoms and nine primary syndrome dimensions (somatization, obsessive-compulsiveness, interpersonal sensitivity, depression, anxiety, anger-hostility, paranoid ideation, phobic anxiety, psychoticism and a complementary global severity index (GSI)).^25^ Items are rated on a five-point Likert scale. Higher scores indicate greater symptom burden.

### MRI Data Acquisition and Preprocessing

Anatomical T1-weighted images were parcellated into 100 cortical regions according to the Schaefer-100 atlas^26^ using FreeSurfer 7.4.1.^27^ FC reconstruction was performed using CATO 3.2.2.^28^ The first 15 seconds of each acquisition were discarded to account for T1 relaxation artifacts. The resulting time series were corrected for motion effects and nuisance signals by regressing out estimated motion parameters, white matter and cerebrospinal fluid signals, as well as the global brain signal.^29^ Subsequently, temporal band-pass filtering (0.01-0.1 Hz) and motion scrubbing^30^ were applied using framewise displacement (FD) and DVARS thresholds (FD = 0.25; DVARS = 1.5). For rs-fMRI data acquisition protocols see eTable 2.

Following preprocessing, subject-specific FC matrices were generated by calculating Pearson correlation coefficients between the mean time series of all Schaefer-100 parcels, resulting in a 100×100 FC matrix for each subject (Figure 1B).^12,15,26^ Site-specific quality control and outlier analyses were performed on the FC matrices (eMethods 2,3). Next, FC matrices were Fisher z-transformed.

**Figure 1.**
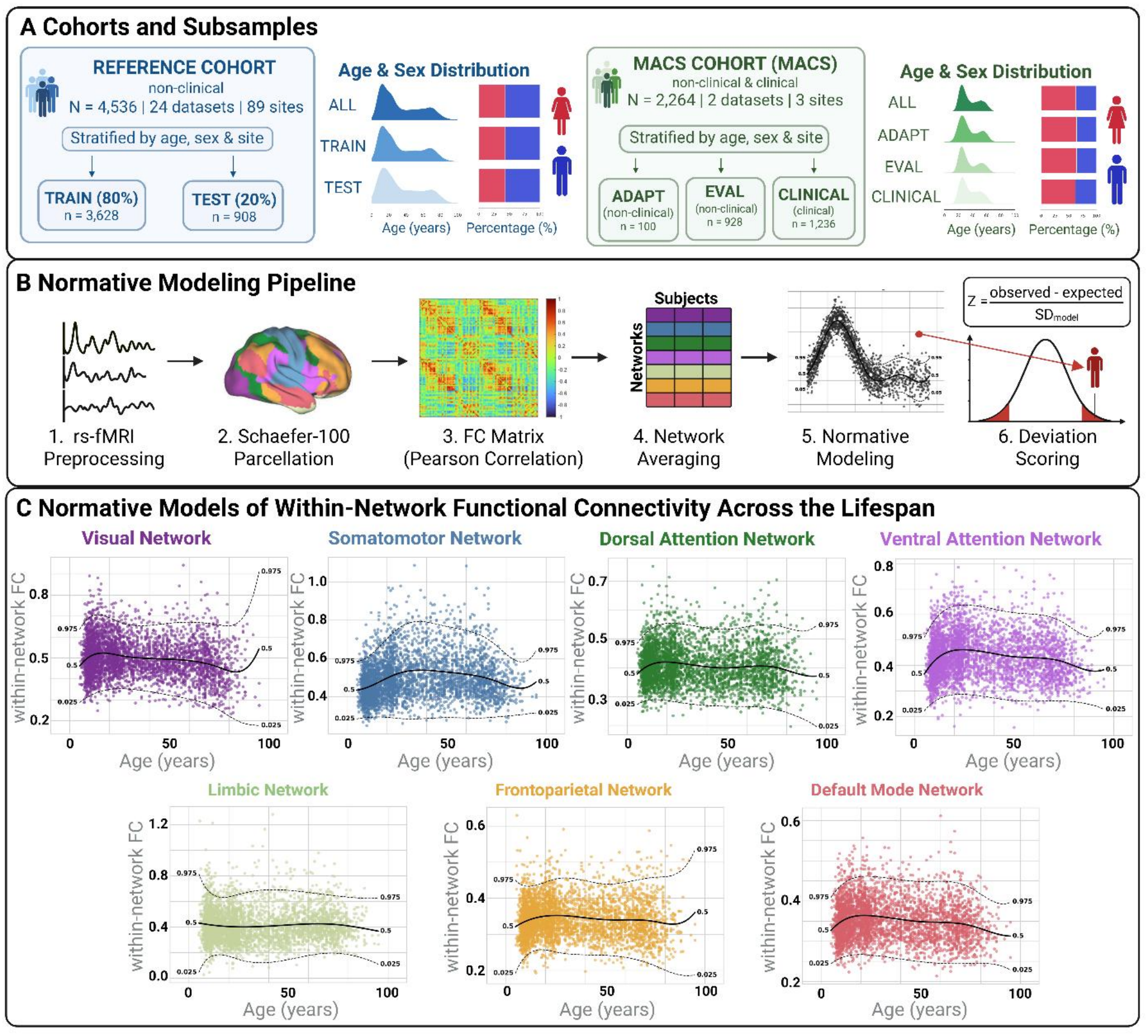
Normative Modeling Pipeline of Resting-State Functional Connectivity. Note. (A) Cohort compositions. The reference cohort was split into training (80%) and test (20%) samples, stratified by age, sex, and site (eFigure 3). Non-clinical individuals from the MACS cohort were divided into an adaptation sample, used to adapt the models to study-specific characteristics, and an evaluation sample; all clinical individuals formed the clinical sample. (B) Schematic representation of the normative modeling pipeline from preprocessing to deviation scoring. Functional Connectivity (FC) was computed as Fisher z-transformed Pearson correlation between regions of the Schaefer-100 parcels and positive connections were averaged within the seven Yeo networks. Deviation scores were computed as z = (observed-expected)/SD_model_ and extreme deviations were defined as |z|>1.96. (C) Normative models of within-network FC across the lifespan for each of the networks, based on the reference training sample. Solid lines indicate the median, dashed lines the 2.5^th^ and 97.5^th^ centiles in line with the threshold for extreme deviations (|z|>1.96). Y-axis scales differ between networks. Abbreviations: MACS = Marburg-Münster Affective Disorders Cohort Study; non-clinical = individuals without mental disorders; clinical = individuals with mental disorders; Adapt = non-clinical subsample of MACS cohort for model adaptation; Eval = non-clinical subsample of the MACS cohort for model evaluation; rs-fMRI = resting-state functional magnetic resonance imaging; FC = functional connectivity; SD = standard deviation.

### Within-Network Functional Connectivity

Within-network FC was computed for each participant and each of the seven RSNs.^14^ Schaefer parcels were assigned to their corresponding RSN according to the Schaefer atlas. For each RSN, connectivity strength was calculated as the mean of all positive correlations between parcel pairs of that RSN, representing the average strength of positive functional coupling between regions within the same network. This resulted in seven network-specific FC values per subject, which were used as input features for NM.

### Statistical Analysis

#### Normative Modeling

We developed seven normative models based on the reference cohort to estimate expected within-network FC as a function of age, sex, and scanner site. Positive z-scores indicate higher-than-expected FC, whereas negative z-scores indicate lower-than-expected FC relative to individuals with comparable demographic characteristics. Normative models were estimated using Hierarchical Bayesian Regression as implemented in the PCNtoolkit 1.2.0^6,31^, which explicitly accounts for site-related variation in multi-site datasets. Models were trained and tested on the reference cohort (REF_train_, *n*=3,628 (80%); REF_test_ *n*=908 (20%)) and transferred to the independent MACS by first adapting the models to study-specific characteristics (MACS_adapt_, *n*=100), then evaluating model performance based on the remaining non-clinical individuals (MACS_eval_, *n*=928) and finally applying the models to the clinical sample (MACS_clinical_, *n*=1,236) (Figure 1A). Deviation scores of MACS_eval_ and MACS_clinical_ were used for all downstream analyses. For details on NM see eMethods 5.

Model performance was evaluated following established recommendations for NM.^32–36^ Measures of explained variance and mean standardized log loss quantified predictive accuracy, and skewness, kurtosis and Q-Q plots assessed calibration of z-scores.

#### Extreme Network Deviations

To assess how extreme deviations in within-network FC behave, we compared the number of extreme deviations across diagnostic groups and examined their distribution across networks. Deviation scores were classified as extreme when |z| > 1.96, corresponding to the outer 5% of the normative distribution, i.e., in the top and bottom 2.5%. Group differences in the number of extreme deviations were assessed using pairwise Mann-Whitney U tests. P-values were corrected using Benjamini-Hochberg false discovery rate (BH-FDR; *q* < .05).

#### Network Deviations across Diagnoses

To examine how deviation scores differ across diagnoses, we compared continuous deviation scores across diagnostic groups using analyses of covariance (ANCOVA) controlling for covariates including age, sex, scanner site, FD, DVARS, and number of scrubbed volumes. Type II sums of squares were used to account for unequal group sizes. P-values were corrected across networks using BH-FDR (*q* < .05). Pairwise post-hoc comparisons were conducted on covariate-residualized deviation scores using independent-sample t-tests, with FDR correction applied separately within each network. Hedges’ g was reported as the effect size. For transdiagnostic approach, see eMethods 6 and eResults1.

#### Associations with Psychopathology

To examine transdiagnostic associations between continuous network deviations and measures of psychopathology, we calculated Spearman partial correlations between deviation scores and SCL-90-R syndromes using the same covariates. P-values were corrected across all network-by-syndrome comparisons using BH-FDR. The same analysis was performed for all SCL-90-R symptoms (eMethods 7, eResults 2).

As a comparison, all downstream analyses were repeated with raw within-network FC adjusted for the same covariates (eMethods 9). Sensitivity analyses additionally adjusted for intracranial volume (eMethods 10, eResults 5) and tested deviation scores of the clinical sample for medication effects (eMethods 8).

## Results

### Normative Model Performance

Across all seven networks, the models showed moderate predictive performance in the reference test set, with explained variance ranging from 0.13-0.25 (eTable 3), indicating a weak age-FC relationship comparable with previous NM studies.^34,35,37^ Despite the limited explained variance, mean standardized log loss values ranged from −0.15 to −0.07, indicating better predictive performance than the baseline model. Moreover, skewness, kurtosis, and Q-Q plots indicate that the resulting z-scores were approximately normally distributed (eFigure 4,5; eTable 3). Normative models are displayed in Figure 1C.

### Extreme Deviations

We first examined extreme deviations by categorizing individuals according to their number of extreme deviations across networks (0,1,2, or ≥ 3; Figure 2A). Across all diagnoses, the majority of individuals (50.4-60.6%; eFigure 6) showed no extreme deviation. Individuals with SSD exhibited the highest number of extreme deviations, with up to five affected networks. Mann-Whitney-U-tests (*p_FDR_*<.05) revealed significantly higher number of extreme deviations in SSD compared with non-clinical individuals (*p_FDR_*=.03) and MDD (*p_FDR_*=.03).

**Figure 2.**
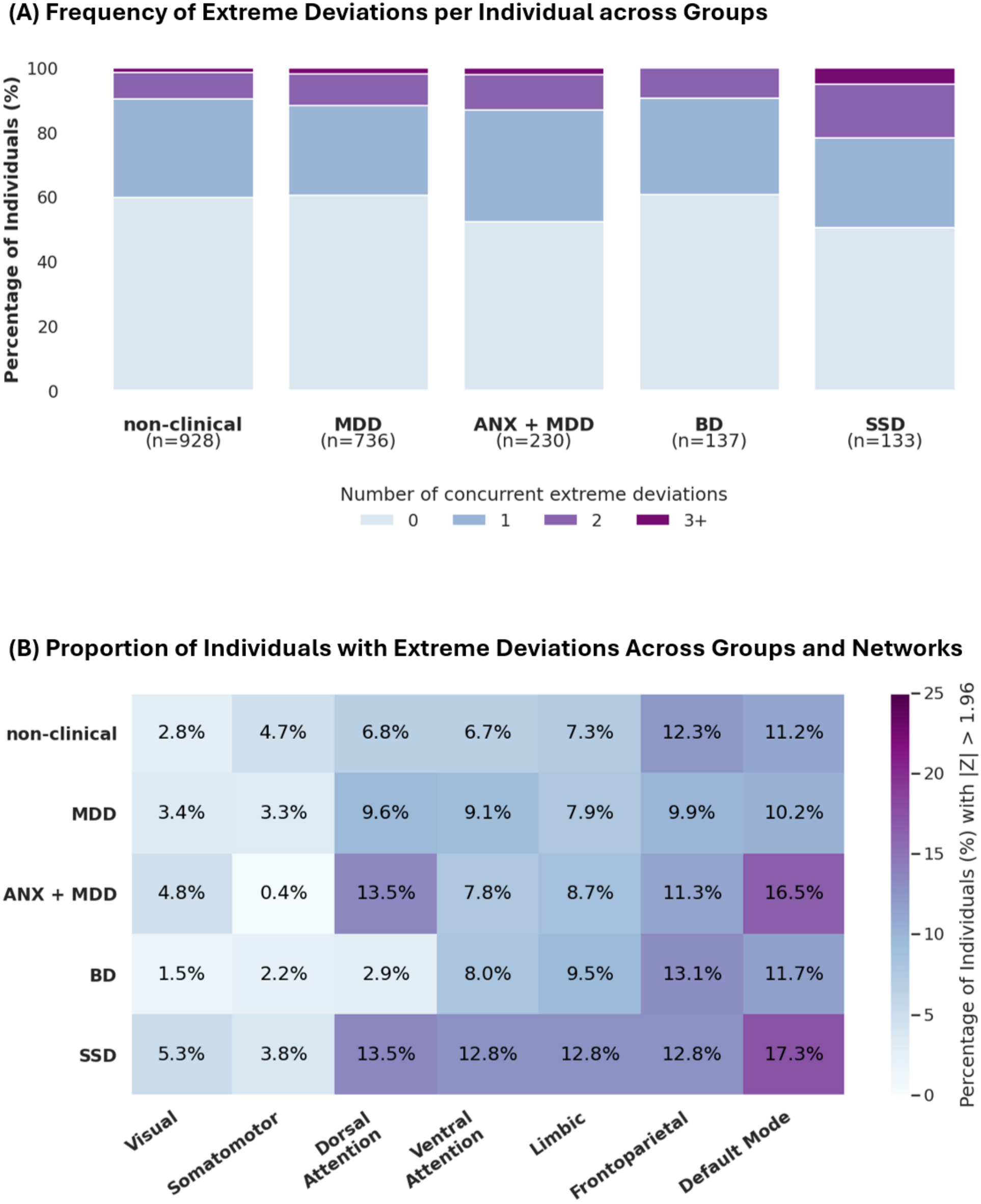
Extreme Deviations Note. (A) Stacked bars show the percentage of individuals within each diagnostic group by the number of concurrent extreme deviations (|z| > 1.96) categorized as exhibiting 0, 1, 2, or ≥ 3 extreme deviations across all seven networks. (B) Heatmap values represent the percentage of individuals within each diagnostic group showing an extreme deviation (|z| > 1.96) in the respective network. Percentages were calculated within diagnostic groups. Abbreviations: non-clinical = individuals without mental disorders; MDD = major depressive disorder; ANX+MDD = anxiety disorder with comorbid MDD; BD = bipolar disorder; SSD = schizophrenia spectrum disorder.

We next examined the distribution of extreme deviations across networks and diagnoses (Figure 2B). Extreme deviations occurred across all seven networks but were most frequent in the default mode (10.2-17.3%), frontoparietal (9.9-13.1%), dorsal (2.9-13.5%) and ventral (6.7-12.8%) attention network across diagnoses. The spatial distribution of extreme deviations indicates substantial heterogeneity, with no single network accounting for most extreme deviations within or across diagnoses, compatible with a many-to-one mapping, where diverse neurobiological deviation patterns are associated with the same diagnosis.

### Mean Deviations compared across Diagnoses

To complement the binary analyses, which capture only the extreme deviations, we used continuous deviation scores to examine the dimensional relationship between network deviations and clinical phenotypes.

Diagnostic groups differed significantly in deviation scores across all networks except the frontoparietal network (ηp²=0.004-0.017; Figure 3A). FDR-corrected post-hoc comparisons revealed significant group differences (Figure 3B, eTable 7). In the default mode network, for instance, SSD showed higher-than-expected FC than all other groups (|g| = 0.35-0.53). In the dorsal attention network, BD showed lower-than-expected FC than all other groups (|g|= 0.27-0.45). Other significant differences across the remaining networks showed less diagnosis-specific patterns (|g| = 0.14-0.37; for pairwise comparisons, see eTable 7). Most diagnostic groups showed widespread deviations across networks, further consistent with a many-to-one mapping, where many neurobiological deviations in diverse networks are associated with the same diagnosis.

**Figure 3.**
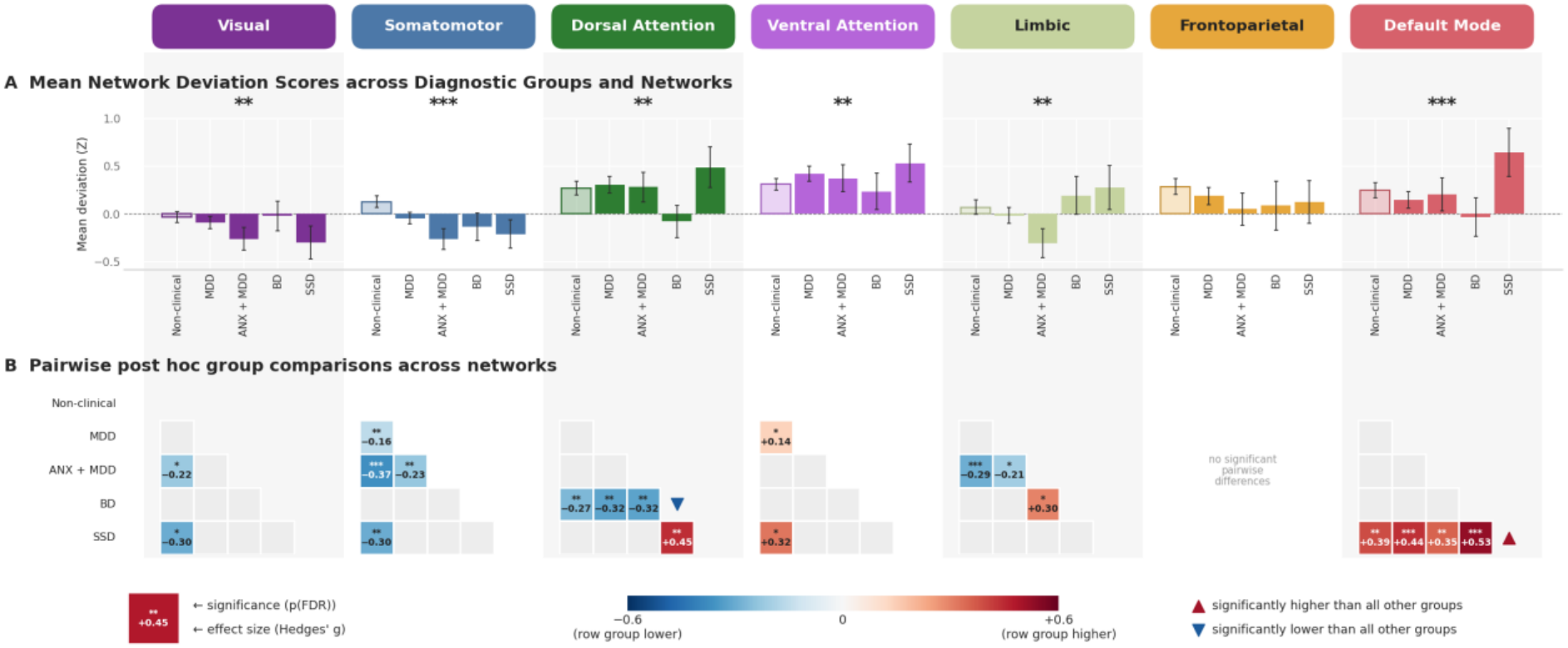
Deviation Profiles across Diagnoses and Networks. Note. (A) Mean deviation (z-) scores across the seven functional networks for the five diagnostic groups (non-clinical, n = 928; MDD, n = 736; ANX + MDD, n = 230; BD, n = 137; SSD, n = 133). Bars indicate mean deviation scores and error bars indicate 95% CIs of the group mean (unadjusted). Bar color indicates networks; lighter shades indicate the non-clinical group. Positive values indicate higher-than-expected functional connectivity (FC) and negative values indicate lower-than-expected FC relative to the normative model. The dashed line indicates zero deviation. Stars above each network indicate a significant diagnostic group effect in an ANCOVA adjusted for age, sex, site, and imaging quality, with p-values FDR-corrected across the seven networks (* p_FDR_ < .05, ** p_FDR_ < .01, *** p_FDR_ < .001). (B) Pairwise post-hoc comparisons between all groups for networks with at least 1 significant pairwise difference. Stars denote FDR-corrected significance (* p_FDR_ < .05, ** p_FDR_ < .01, *** p_FDR_ < .001). Cells show Hedges’ g (row group minus column group); red and blue indicate significantly higher and lower deviation scores, respectively, and gray indicates nonsignificant differences. Triangles indicate groups with significantly higher (▴) or lower (▾) deviation scores than all other groups. Abbreviations: non-clinical = individuals without mental disorders; MDD = major depressive disorder; ANX+MDD = anxiety disorder with comorbid MDD; BD = bipolar disorder; SSD = schizophrenia spectrum disorder.

### Deviations associated with Transdiagnostic Psychopathology

Moving beyond diagnostic categories, we examined the transdiagnostic associations between continuous network deviations and dimensions of psychopathology (Figure 4). Spearman partial correlations between deviation scores and SCL-90-R syndromes revealed predominantly negative associations between deviation scores and syndrome severity across networks, whereas the ventral attention network showed exclusively positive associations. Somatomotor deviation scores were significantly negatively associated with eight of nine syndromes (r = −0.10 to −0.05) and the GSI (r = −0.08), with no significant effect for somatization (r = −0.04). Medication status was associated with lower somatomotor deviation scores (eResults 3) and may partly explain the broader psychopathology finding. Altogether, these findings are aligned with a one-to-many relationship, where deviations within a single network are associated with multiple dimensions of psychopathology.

**Figure 4.**
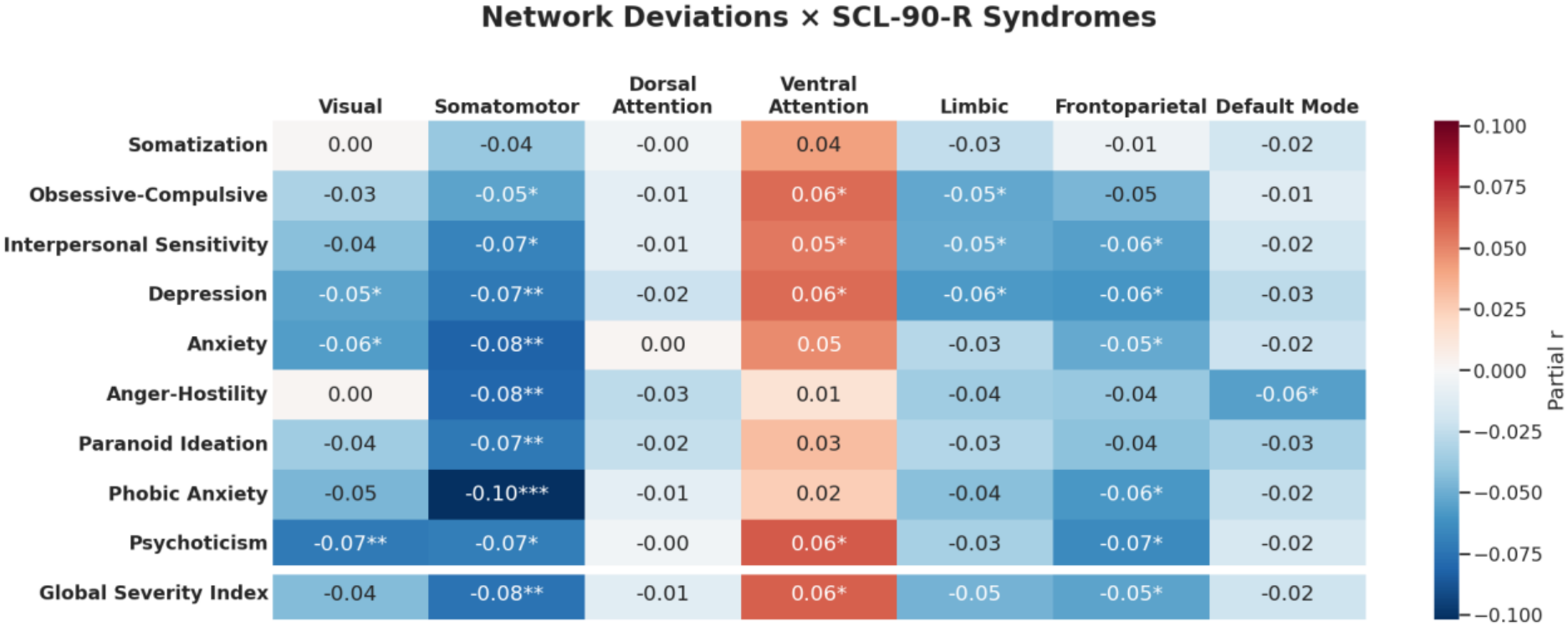
Partial Correlations Between Network Deviation Scores and SCL-90-R Syndromes. Note. Heatmap of Spearman partial correlation coefficients between deviation scores in each of the seven Yeo networks and SCL-90-R syndrome scales, controlling for age, sex, site, FD, DVARS, and number of scrubbed volumes; reported p-values are globally FDR-corrected (* p_FDR_ < .05, ** p_FDR_ < .01, *** p_FDR_ < .001).

### Comparison Deviation vs. Raw Scores

Deviation scores and covariate-adjusted raw FC yielded comparable effect sizes (non-clinical vs. clinical: |g| = 0.01-0.22 (z) vs. 0.00-0.21 (raw); diagnostic groups: ηp² = 0.004-0.017 (z) vs. 0.005-0.015 (raw); 95% CIs of paired differences within ±0.05 and ±0.005, respectively; eResults 4, eFigure 12).

## Discussion

In this study, we developed normative models of within-network FC and applied them to a transdiagnostic clinical cohort to estimate individual deviation scores. We investigated both binary extreme deviations and continuous deviation scores against categorical diagnoses and dimensions of psychopathology and demonstrate the “many-to-many” relationship between neurobiological alterations and clinical phenotypes in mental disorders.

The models showed good calibration after transfer, as indicated by Q-Q plots, skewness and kurtosis of the resulting z-score distributions, suggesting approximate normality, despite reduced explained variance, consistent with previous studies indicating that age and sex are weak predictors of within-network FC.^35,37–39^ Therefore, the models retained their ability to estimate expected FC in unseen data. Effect sizes were comparable with those reported in optimal case-control neuroimaging studies^9^ and similar to those of covariate-adjusted raw FC (eResults 4), indicating that deviation scores retain group-level sensitivity. The value of NM in the context of FC therefore may lie less in group-level effects than in standardizing each individual against a reference distribution, which allows individual-level quantification of deviations, e.g. extreme deviations, and deviation profiling, consistent with emerging clinical applications of individualized deviation frameworks.^19,20^ Whether deviation scores outperform raw scores for individual-level inferences remains to be further examined.^35^

Using |z|>1.96 to identify extreme deviations, we found that extreme deviations were relatively uncommon, indicating that they are neither ubiquitous in clinical populations nor exclusive to them. Extreme deviation counts differed significantly between SSD and non-clinical individuals and MDD, suggesting widespread network involvement of extreme deviations in SSD. Limited overlap in extreme deviation patterns within and across diagnoses highlighted neurobiological heterogeneity, consistent with a many-to-one relationship, where diverse neurobiological deviation patterns occur within the same diagnosis and challenging the assumption that categorical diagnoses map onto distinct neurobiological signatures.^6,40^

Because extreme deviations capture only the tails of the normative distribution, we additionally examined continuous deviation scores to characterize subtler differences in network-level FC across diagnoses. These differences were partly diagnosis-specific: individuals with SSD showed significantly higher deviation scores in the default mode network than all other groups, and individuals with BD showed lower deviation scores in the dorsal attention network than all other groups. In other networks, differences were shared across diagnoses. In the somatomotor network, for example, several diagnostic groups differed significantly but none differed from all others. This mixed pattern of network deviations in diagnostic groups is further consistent with the many-to-one mapping, where many neurobiological alterations are associated with the same diagnosis.

We next examined associations between network deviations and clinical phenotypes across diagnostic boundaries.^41,42^ Deviation scores were predominantly negatively correlated with SCL-90-R syndromes. The somatomotor network showed the most widespread pattern, with significant negative correlations across eight of nine syndromes, and GSI. Rather than indicating syndrome-specific pathology, lower-than-expected somatomotor FC was associated with greater global symptom burden, consistent with the network’s proposed role in transdiagnostic psychopathology, including externalized behaviors, impulsivity and cognitive dysfunction.^43^ However, medication status was associated with lower somatomotor deviation scores, so part of the somatomotor findings may reflect medication effects rather than signatures of disorders themselves. The ventral attention network showed exclusively positive correlations across all nine syndromes, four of which, as well as the GSI, were significant, indicating that higher-than-expected FC may be associated with greater symptom severity. These findings support a one-to-many mapping, where deviations within a single network relate to multiple psychopathological dimensions across diagnostic boundaries.

Taken together, our findings support a many-to-many relationship between neurobiological deviations and clinical phenotypes, where the same diagnostic category maps onto diverse patterns of network-level deviations (many-to-one), while deviations within individual networks relate to multiple psychopathological dimensions (one-to-many). NM provides a complementary framework for characterizing neurobiological heterogeneity beyond categorical diagnoses by quantifying individual deviations from normative patterns. Further research is needed to determine the clinical utility of these deviation profiles.

## Limitations

The reference cohort lacked information on ethnicity, education, or socioeconomic status, limiting global representativeness and potentially introducing sampling biases.^44–46^

Here, “normative” refers solely to the statistical central tendency of a reference population, without evaluative or pathological connotations.^31,35^ Given substantial individual variability in within-network FC, deviation scores should be interpreted as quantitative departures from the expected reference distribution that may be adaptive or compensatory rather than inherently pathological.

## Future Directions

Future work should investigate the clinical utility of deviation scores, their temporal stability and dynamics across illness trajectories, their sensitivity to therapeutic interventions, and their potential to predict treatment response.

Within-network FC captures only one level of functional organization. Future studies should extend this framework by incorporating complementary measures, including single-edge connectivity, between-network connectivity, subcortical structures or other imaging modalities. Integrating these complementary measures may enable a multidimensional characterization of individual neurobiological profiles and may help to identify patterns with greater clinical relevance.

## Conclusion

Applying normative models of within-network FC to an independent transdiagnostic cohort, we found that distinct deviations in network FC accompanied the same psychiatric diagnosis (many-to-one), while similar network deviations accompanied diverse transdiagnostic clinical symptoms (one-to-many). These findings support a many-to-many relationship between neurobiological deviations and clinical phenotypes, underscoring the need to complement case-control comparisons with individual-level characterization. Normative modeling provides a framework for quantifying such individual deviations relative to a population reference. Reproducibility and clinical utility remain to be established.

## Author Contributions

Timm and Repple had full access to all the data in the study and takes responsibility for the integrity of the data and the accuracy of the data analysis.

*Concept and design:* Timm, Gruber, Repple, van den Heuvel.

*Acquisition, analysis, or interpretation of data:* All authors.

*Drafting of the manuscript:* Timm, Gruber, Repple.

*Critical revision of the manuscript for important intellectual content:* All authors.

*Statistical analysis:* Timm, Gruber, Repple, Winter, Parto-Dezfouli.

*Administrative, technical, or material support:* Timm, Gruber, Repple, Winter, Libedinsky, van den Heuvel, Parto-Dezfouli, Kircher, Dannlowski, Reif.

*Obtained Funding:* Kircher, Dannlowski.

*Supervision:* Repple.

## Data Sharing Statement

Given local restrictions of the General Data Protection Regulation, data cannot be made publicly available. However, data from this study can be accessed upon reasonable request to the principal investigators Prof. Dr. Repple.

## AI Statement

During the preparation of the manuscript, the authors used ChatGPT (GPT-6, OpenAI, 2026) and Sonnet (model 5.5, Anthropic, 2026) to improve readability and language of the manuscript. After using these tools, the authors thoroughly reviewed and edited the content as necessary and take full responsibility for the content of this work.

