## Supplemental Material for "Normative Models for Brain Network Connectivity in Mental Disorders"

### Supplementary Online Content


eMethods 1. Study Descriptions and Resting-State fMRI Acquisition

eMethods 2. Data Cleaning, Quality Control, Outlier Analysis, and Data Splits in the Reference Cohort

eMethods 3. Data Cleaning, Quality Control, Outlier Analysis, and Data Splits in the MACS Cohort

eMethods 4. Exclusion Criteria of the MACS Cohort

eMethods 5. Details on Normative Modeling

eMethods 6. Mean Network Deviation Scores of Clinical vs Non-Clinical Groups Across Networks: A Transdiagnostic Approach

eMethods 7. Associations With Psychopathology on the Symptom Level

eMethods 8. Network Deviation Scores by Medication Status in the Clinical Sample

eMethods 9. Comparison Between Deviation Scores and Raw Scores

eMethods 10. Sensitivity Analysis for Intracranial Volume

eResults 1. Mean Network Deviation Scores of Clinical vs Non-Clinical Groups Across Networks: A Transdiagnostic Approach

eResults 2. Associations With Psychopathology

eResults 3. Network Deviation Scores by Medication Status in the Clinical Sample

eResults 4. Comparison Between Deviation Scores and Raw Scores

eResults 5. Sensitivity Analysis for Intracranial Volume

eTable 1. Demographic and Clinical Characteristics of the MACS Cohort

eTable 2. Resting-State Functional MRI Acquisition Parameters by Dataset and Site

eTable 3. Model Performance and Calibration in the Reference Test Set and the MACS Evaluation Set

eTable 4. ANCOVA Results: Non-Clinical vs Clinical Individuals

eTable 5. Post Hoc Comparison: Non-Clinical vs Clinical Individuals

eTable 6. ANCOVA Results: Diagnostic Groups

eTable 7. Post Hoc Comparisons: Diagnostic Groups

eTable 8. Associations of Medication Status With Network Deviation Scores in the Clinical Sample

eFigure 1. Sample Selection for the Reference Cohort

eFigure 2. Sample Selection for the MACS Cohort

eFigure 3. Age and Sex Distribution of Reference and MACS Samples

eFigure 4. Distribution of Deviation Scores in the Reference Cohort

eFigure 5. Distribution of Deviation Scores in the MACS Cohort

eFigure 6. Contingency Table of Extreme Deviations by Diagnostic Group

eFigure 7. Deviation Profiles of Non-Clinical and Clinical Groups

eFigure 8. Association Between Network Deviation Scores and SCL-90-R Symptoms eFigure 9. Diagnostic Group Differences in Raw Within-Network FC

eFigure 10. Association Between Raw Within-Network FC and SCL-90-R Syndromes

eFigure 11. Association Between Raw Within-Network FC and SCL-90-R Symptoms

eFigure 12. Effect Sizes of Group Differences for Deviation Scores and Raw FC

eFigure 13. Associations of Deviation Scores vs Raw Within-Network FC Scores

eFigure 14. Syndrome Associations Additionally Adjusted for Intracranial Volume

eFigure 15. Network Deviation Scores by Medication Status in the Clinical Sample

References

#### **eMethods 1.** *Study descriptions & Resting-State fMRI Acquisition*

**ABIDE.** The Autism Brain Imaging Data Exchange (ABIDE)[1] involves 17 international sites to share resting-state functional magnetic resonance imaging (rsfMRI) data, as well as anatomical and phenotypic datasets. Assembled from studies conducted at multiple locations, ABIDE integrates data from individuals with autism spectrum disorder (ASD) and Control subjects. ABIDE was accessed through the NITRC / 1000 Functional Connectomes Project web platform. eTable 2 details the acquisition parameters of the rsfMRI data.

**ABIDEII.** The Autism Brain Imaging Data Exchange II (ABIDE-II)[2] is established to advance research on the brain of individuals with ASD. Serving as an extension of the first ABIDE initiative, ABIDE-II includes data from both individuals with ASD and Controls, with an age range of 5 to 64 years old, collected from 32 different sites. ABIDE-II was accessed through the NITRC / 1000 Functional Connectomes Project web platform. eTable 2 details the acquisition parameters of the rsfMRI data.

**ADHD-200.** The ADHD-200 consortium is an initiative dedicated to accelerating the research on the neural mechanisms underlying attention deficit hyperactivity disorder (ADHD) using open data-sharing and discovery-based science.[3] The consortium offers public access to rsfMRI and anatomical datasets, compiled from eight independent imaging sites. These datasets include both typically developing individuals and those with ADHD, ranging in age from 7 to 21 years. ADHD-200 was accessed through the NITRC / 1000 Functional Connectomes Project web platform. eTable 2 details the acquisition parameters of the rsfMRI data.

**B-SNIP.** The Bipolar & Schizophrenia Consortium for Parsing Intermediate Phenotypes (B SNIP) aims to explore genetic, physiological, and cognitive markers across a range of clinical phenotypes within the psychosis spectrum, including patients with schizophrenia (SCZ), bipolar disorder (BD), schizoaffective disorder (SCA), their first-degree relatives, and healthy controls.[4] The goal of B-SNIP is to evaluate the distinctiveness of psychosis diagnoses and identify biological markers. B-SNIP was obtained from the NIMH Data Archive (NDAR ID: 2274). eTable 2 details the acquisition parameters of the rsfMRI data.

**B-SNIP2.** The Bipolar & Schizophrenia Consortium for Parsing Intermediate Phenotypes 2 (B SNIP2) continues the B-SNIP cohort, recruiting a completely new sample of patients with SCZ, BD, SCA, and healthy controls.[5] B-SNIP2 includes clinical, psychosocial, electrophysiological, imaging, and blood biomarkers for psychotic disorders. B-SNIP2 was obtained from the NIMH Data Archive (NDAR ID: 2165). eTable 2 details the acquisition parameters of the rsfMRI data.

**BrainGluSchi.** BrainGluSchi is a case-control study conducted at the University of New Mexico that examined glutamate plus glutamine and other neurometabolites using proton magnetic resonance spectroscopic imaging in clinical individuals with schizophrenia and non-clinical individuals across a broad age range.[6] Clinical individuals were diagnosed with schizophrenia according to DSM-IV-TR criteria. BrainGluSchi was downloaded from SchizConnect (http://schizconnect.org). eTable 2 details the acquisition parameters of the rsfMRI data.

**BrainLat.** The Latin American Brain Health Institute dataset (BrainLat) is a multimodal neuroimaging project investigating four different neurodegenerative disorders: Alzheimer's disease (AD), behavioral variant FTD, Parkinson’s disease (PD), and multiple sclerosis, along with Controls.[7] The BrainLat project aims to provide data from underrepresented backgrounds by recruiting subjects from five different countries in Latin America. BrainLat was downloaded from the Synapse project (https://www.synapse.org/). eTable 2 details the acquisition parameters of the rsfMRI data.

**CNP.** The Consortium for Neuropsychiatric Phenomics (CNP), funded by the NIH Roadmap Initiative, comprises extensive neuropsychological assessments as well as studies on brain function and anatomy. The study focuses on three psychiatric conditions: SCZ, BD, and ADHD, along with healthy Controls.[8] CNP was downloaded from OpenNeuro (http://openneuro.org, accession number ds000030). eTable 2 details the acquisition parameters of the rsfMRI data.

**COBRE.** The Centre for Biomedical Research Excellence (COBRE) supports the establishment and development of innovative, state-of-the-art biomedical and behavioral research centers. The study includes multimodal neuroimaging data from patients with SCZ and matched Controls.[9] COBRE was downloaded from SchizConnect (http://schizconnect.org). eTable 2 details the acquisition parameters of the rsfMRI data.

**HBN.** The Healthy Brain Network (HBN) is an initiative focused on collecting and sharing data from children and adolescents with ages ranging from 5 to 21 years old.[10] The study includes data on psychiatric, behavioral, cognitive, and lifestyle phenotypes, as well as multimodal brain imaging, electroencephalography, digital voice and video recordings, genetics, and actigraphy. HBN was accessed through the 1000 functional connectome portal (http://fcon_1000.projects.nitrc.org/indi/cmi_healthy_brain_network/). eTable 2 details the acquisition parameters of the rsfMRI data.

**HCP Depression.** The Boston Adolescent Neuroimaging of Depression and Anxiety (BANDA) study is a Connectomes Related to Human Disease project built on Human Connectome Project methods.[11] It collected imaging, clinical, and neuropsychological data from adolescents aged 14 to 17 years, including clinical adolescents with anxious and/or depressive disorders and non-clinical adolescents. BANDA was obtained from the NIMH Data Archive (https://nda.nih.gov/study.html?id=2505). eTable 2 details the acquisition parameters of the rsfMRI data.

**MTA.** The Multimodal Treatment Study of ADHD (MTA) is a multisite longitudinal study that began as a randomized treatment trial of children with ADHD, with primary results published in 1999. A neuroimaging follow-up examined young adults with a childhood diagnosis of ADHD (clinical) and non-clinical comparison participants at six sites, in a 2 × 2 design with and without regular cannabis use.[12] MTA was obtained from the Addiction Connectome Preprocessed Initiative (http://fcon_1000.projects.nitrc.org/indi/ACPI/html/acpi_mta_1.html). eTable 2 details the acquisition parameters of the rsfMRI data.

**NIFD.** The Frontotemporal lobar degeneration neuroimaging initiative (NIFD), funded by the National Institute of Aging, aims to identify neuroimaging biomarkers for frontotemporal dementia (FTD) and to assess these biomarkers in comparison to other biomarkers for diagnostic purposes.[13] The Principal Investigator of NIFD was Dr. Howard Rosen, MD at the University of California, San Francisco. The data are the result of collaborative efforts at three sites in North America. Additional information on participation and protocols is available at http://memory.ucsf.edu/research/studies/nifd. Data were obtained from the LONI-IDA (https://ida.loni.usc.edu/). eTable 2 details the acquisition parameters of the rsfMRI data.

**NKI-Enhanced.** The Enhanced Nathan Kline Institute - Rockland Sample (NKI-Enhanced) represents a large cross-sectional study that focuses on brain development, maturation, and aging.[14] The study includes data from over 1,000 participants and incorporates both multimodal neuroimaging and an extensive set of neurobehavioral assessments. NKI-Enhanced was accessed through the NITRC / 1000 Functional Connectomes Project web platform. eTable 2 details the acquisition parameters of the rsfMRI data.

**NMorphCH.** The Neuromorphometry by Computer Algorithm Chicago (NMorphCH) dataset is a multimodal neuroimaging dataset collected at Northwestern University (Chicago, IL). It comprises structural, diffusion-weighted, and functional MRI data (resting-state and n-back task) of clinical individuals with schizophrenia spectrum disorders and non-clinical individuals.[15] The data and acquisition parameters were obtained via SchizConnect (https://schizconnect.org/uploads/NMorphCH_data_description.pdf). eTable 2 details the acquisition parameters of the rsfMRI data.

**OASIS3.** The Open Access Series of Imaging Studies (OASIS3) is a neuroimaging collection freely accessible to the scientific community.[16] OASIS3 provides longitudinal multimodal neuroimaging data along with clinical and cognitive information from over 1,000 participants, aiming to explore normal aging and AD (www.oasis-brains.org). OASIS3 was accessed through the XNAT Central web platform (https://central.xnat.org/data/projects/OASIS3). eTable 2 details the acquisition parameters of the rsfMRI data.

**OCD-Pediatric.** The Brain Function and Genetics in Pediatric Obsessive-Compulsive Behaviors (OCD-Pediatric) includes children and adolescents with obsessive-compulsive behaviors.[17] The study aims to investigate the relationship between functional connectivity alterations in the fronto-striatal-thalamic circuitry and obsessive compulsive behaviors, detect genetic variants associated with these connectivity changes, and integrate MRI and genetic data to uncover variants related to fronto striatal-thalamic circuitry structures. OCD-Pediatric was obtained from the NIMH Data Archive (NDAR ID: 2955). eTable 2 details the acquisition parameters of the rsfMRI data.

**OCD-Task.** The Task Control circuit targets for obsessive compulsive behaviors in children (OCD-Task) investigates how task control circuits influence obsessive-compulsive symptoms in children, focusing on fronto-parietal and cingulo-opercular circuits.[18] The research aims to assess the relationship between these brain circuitries and obsessive-compulsive severity, and determine how task control circuit changes correlate with symptom reductions following cognitive behavioral therapy. Scans from subjects before intervention were included in the analyses. OCD-Task was obtained from the NIMH Data Archive (NDAR ID: 3044). eTable 2 details the acquisition parameters of the rsfMRI data.

**OpenPain Brain.** The OpenPain Brain dataset originates from a multi-site case-control study investigating resting-state brain network changes in chronic back pain.[19] It includes adults with chronic musculoskeletal low back pain, without other chronic pain conditions or major neurological or psychiatric disease, and age-, sex-, and IQ-matched pain-free individuals, recruited at two sites (Cambridge, UK, and Osaka, Japan). The data were obtained from the OpenPain Project database (https://www.openpain.org). eTable 2 details the acquisition parameters of the rsfMRI data.

**OpenPain PL.** The OpenPain PL dataset originates from a randomized controlled trial investigating brain and psychological determinants of placebo pill response in adults with chronic low back pain.[20] Participants without other chronic pain conditions or neurological or psychiatric disorders were randomized to placebo pill treatment or no treatment. The data were obtained from the OpenPain Project database (https://www.openpain.org). eTable 2 details the acquisition parameters of the rsfMRI data.

**Parkinson´s disease Yoneyama.** The Parkinson’s disease Yoneyama aimed to identify functional connectivity alterations related to olfactory dysfunction in patients with PD.[21] The study included PD patients with and without hyposmia, and healthy controls. This dataset was accessed through OpenfMRI (https://www.openfmri.org/, accession number ds000245). eTable 2 details the acquisition parameters of the rsfMRI data.

**SRPBS1600.** The Japanese Strategic Research Program for the Promotion of Brain Science (SRPBS) features multisite T1w and rsfMRI data that covers a range of psychiatric disorders, including SCZ, BD, ASD, MDD, and chronic pain, among others. [22] SRPBS was accessed through the ATR BICR Resource web platform (https://bicr-resource.atr.jp/srpbs1600/). eTable 2 details the acquisition parameters of the rsfMRI data.

**Parkinson´s disease Tao Wu and NEUROCON.** The Parkinson’s disease Tao Wu and NEUROCON focuses on identifying replicable functional connectivity (FC) changes in PD through rs-fMRI scans.[23] Parkinson’s disease Tao Wu and NEUROCON were acquired in China and Romania, respectively. Both datasets were accessed through the 1000 functional connectome portal (https://fcon_1000.projects.nitrc.org/indi/retro/parkinsons.html). eTable 2 details the acquisition parameters of the rsfMRI data.

#### **eMethods 2.** *Data Cleaning, Quality Control, Outlier Analysis and Data Splits in the Reference Cohort*

Sample sizes were reduced in sequential steps which included (1) data cleaning, (2) quality control, (3) functional connectivity (FC) outlier analysis and (4) train-test splitting. A flow chart of the sample size reduction can be found in eFigure1.

**(1)** **Data cleaning.** To obtain a normative sample of only non-clinical participants who is independent of the MACS cohort, all MACS subjects and all individuals with a clinical diagnosis were removed from the multi-site FC dataset before any further processing so that the normative models could subsequently be applied to MACS without overlap between model training and application. This step reduced the sample from 13,071 to 5,154 (n=7,917 excluded; eFigure1).

All following (2) quality Control and (3) FC outlier analyses were performed on the FC matrices and applied separately within each scanner site to account for inter-site variability.

**(2)** **Quality control.** Subjects were flagged if the number of scrubbed volumes, mean FD, or mean DVARS deviated by more than three standard deviations (SDs) from the site-specific mean.

**(3)** **FC outlier analysis.** Subjects were flagged if (i) their mean positive FC across the upper triangle of the FC matrix deviated by more than three SDs from the site-specific mean, or if (ii) more than 1% of their edges deviated by more than three SDs from the site-specific edge-wise distribution.

Both procedures (2 and 3) were run in parallel on the same sample, and subjects meeting any criterion were excluded. In the reference cohort quality control flagged 188 of 5,154 subjects (3.6%) and FC outlier analysis flagged 36 (0.7%), resulting in 211 unique exclusions (13 subjects met both criteria).

**(4)** **Train-Test Splitting.** Sites with fewer than five participants were removed (12 sites, 28 participants). Participants were then stratified by age quintile × sex × site, and strata with fewer than five participants were removed (173 strata, 379 participants; 8 sites were removed entirely). The remaining 4,536 participants from 89 sites were split 80/20 into a training set ($n = 3{,}628$) and a test set ($n = 908$).

#### **eMethods 3.** *Data Cleaning, Quality Control, Outlier Analysis and Data Splits in the MACS Cohort*

Sample sizes were reduced in sequential steps which included (1) data cleaning, (2) quality control, (3) functional connectivity (FC) outlier analysis and (4) train-test splitting. A flow chart of the sample size reduction can be found in eFigure2.

**(1)** **Data cleaning.** Baseline FC data and clinical data were merged, and only subjects with both data types were retained. We excluded participants who dropped out, with a missing values (diagnosis, dropout status, or sex) or with the diagnosis anxiety disorder because the sample size was too small. Schizophrenia and schizoaffective disorder were combined into one group (schizophrenia spectrum disorders). This step reduced the sample from 2,974 to 2,384 participants ($n = 590$ excluded; eFigure2).

All following (2) quality control and (3) outlier analyses were performed on the FC matrices and applied separately within each scanner site to account for inter-site variability.

**(2)** **Quality control.** Subjects were flagged if the number of scrubbed volumes, mean FD, or mean DVARS deviated by more than three standard deviations (SDs) from the site-specific mean.

**(3)** **FC outlier analysis.** Subjects were flagged if (i) their mean positive FC across the upper triangle of the FC matrix deviated by more than three SDs from the site-specific mean, or if (ii) more than 1% of their edges deviated by more than three SDs from the site-specific edge-wise distribution.

Both procedures were run in parallel on the same sample, and subjects meeting any criterion were excluded. In the MACS cohort, quality control flagged 98 of 2,384 subjects (4.1%) and FC outlier analysis flagged 30 (1.3%), resulting in 120 unique exclusions (8 met both criteria).

**(4) Train-Test Splitting.** The MACS sample was split into an adaptation sample of n=100 non-clinical individuals, to adapt the models to study-specific characteristics, into an evaluation sample which included the remaining non-clinical individuals (n=928) to evaluate model performance, and into a clinical sample (n=1,236) comprising all individuals with a psychiatric diagnosis, to which the adapted normative models were applied. All downstream analyses were based on the evaluation and clinical sample.

#### **eMethods 4.** *Exclusion Criteria of MACS Cohort*

Exclusion criteria included neurological disorders, history of seizures, head trauma or loss of consciousness, severe physical impairment, pregnancy, untreated hypothyroidism, claustrophobia, color blindness, general MRI contraindications, and lifetime alcohol dependence.

#### **eMethods 5.** *Details on Normative Modeling*

Normative models were established separately for each of the seven networks using Hierarchical Bayesian Regression with a Gaussian likelihood as implemented in the PCNtoolkit (version 1.2.0)[24], which explicitly accounts for site-related variation in multi-site datasets. Age was entered as covariate, scanner site and sex as batch effects. Mean and variance of functional connectivity were modeled as non-linear functions of age using cubic B-splines (5 knots). Sex and scanner site were included as random intercepts of the mean. Models were estimated with Markov Chain Monte Carlo sampling (No-U-Turn Sampler; 4 chains, 1,500 samples each after 500 tuning steps).

Normative models were trained and tested on the reference cohort. Therefore, the reference cohort was split into independent training ($\text{REF}_{\text{train}}$, 80%) and test ($\text{REF}_{\text{test}}$, 20%) sets, stratified by age, sex, and scanner site to preserve the demographic composition. Demographic compositions of each reference sample are illustrated in eFigure3A. Strata containing fewer than five participants were excluded prior to splitting, resulting in the removal of 20 scanner sites with insufficient sample sizes (eFigure 1).

To transfer the pretrained models to the independent MACS cohort, individuals without a psychiatric diagnosis were divided into an adaptation set ($\text{MACS}_{\text{adapt}}$; $n = 100$) and an independent evaluation set ($\text{MACS}_{\text{eval}}$; $n = 928$), again stratified for age, sex, and scanner site. Demographic compositions of each MACS sample are illustrated in eFigure3B. The adaptation set was used exclusively to recalibrate the NMs to study-specific characteristics of the MACS dataset, whereas the evaluation set was used to assess model performance following adaptation. Finally, the adapted normative models were applied to the clinical cohort ($\text{MACS}_{\text{clinical}}$; $n = 1,236$) to estimate individual deviation scores. Deviation scores of $\text{MACS}_{\text{eval}}$ and $\text{MACS}_{\text{clinical}}$ were used for all downstream analyses.

#### **eMethods 6.** *Mean Network Deviation Scores of Clinical vs. Non-Clinical Groups Across Networks: A Transdiagnostic Approach*

To examine group differences in continuous deviation scores, we additionally compared non-clinical vs. clinical groups using analyses of covariance (ANCOVA) controlling for age, sex, scanner site, FD, DVARS, and number of scrubbed volumes. Type II sums of squares were used to account for unequal group sizes. P-values were corrected across networks using the Benjamini-Hochberg false discovery rate (BH-FDR; $q < .05$). Pairwise post-hoc comparisons were conducted on covariate-residualized connectivity values using independent-sample t-tests, with FDR correction applied separately within each network. Hedges’ g was reported as the effect size. Results are reported in eResults 1.

#### **eMethods 7.** *Associations with Psychopathology on the Symptom Level*

To examine transdiagnostic associations between Continuous network deviations and measures of psychopathology, we calculated Spearman partial correlations between deviation scores and SCL-90-R symptoms controlling for covariates including age, sex, scanner site, FD, DVARS, and number of scrubbed volumes. P-values were corrected across all network-by-symptom comparisons using BH-FDR. See eFigure 8 for correlation matrix of network deviation scores and all SCL-90-R symptoms.

#### **eMethods 8.** *Network Deviation Scores by Medication Status in the Clinical Sample*

To examine whether medication status affected network deviation scores, we fitted linear regression models in the clinical sample for each network with medication status (any vs. none) as predictor, adjusted for the covariates used in the main analyses (age, sex, site, FD, DVARS, number of scrubbed volumes). P-values were corrected for multiple comparisons across the seven networks using Benjamini-Hochberg false discovery rate.

#### **eMethods 9.** *Comparison between Deviation Scores and Raw Scores*

All downstream analyses were repeated with raw within-network FC (the values entering the normative models) in the same participants, and with the same covariates (age, sex, site, FD, DVARS, scrubbed volumes). Group differences were tested per network with type II ANCOVAs (non-clinical vs. clinical; non-clinical vs. diagnostic groups) and Benjamini-Hochberg false discovery rate (FDR) correction across the seven networks. Post hoc pairwise t tests (Welch correction for unequal group sizes) yielded Hedges’ g on scores from which only the main effects of the covariates had been regressed out. Associations with the SCL-90-R subscales (nine syndromes and Global Severity Index) and the 90 individual items were estimated as partial Spearman correlations controlling for the same covariates, with FDR correction across all network-scale pairs.

Deviation and raw scores were compared as the difference Z - raw in three ways. First, we counted FDR-significant networks (ANCOVA group effects) per score type and tested the difference $\theta$ against a null distribution from 10,000 permutations of the group labels, identical for both score types. Second, we computed paired bootstrap 95% CIs (percentile method; 5,000 resamples, 2,000 for correlations) for the differences in absolute Hedges’ g (non-clinical vs. clinical), partial $\eta^2$ (diagnostic groups), and absolute partial correlations, per network and averaged across networks. Participants were resampled within diagnostic groups, the same resampled participants entered both score types, and covariate adjustment was re-estimated in each resample.

#### **eMethods 10.** *Sensitivity Analyses for Intracranial Volume*

We conducted a sensitivity analysis for intracranial volume. Therefore we recomputed the transdiagnostic associations between continuous network deviations and measures of psychopathology and additionally adjusted for estimated intracranial volume (eTIV). To be more precise we calculated Spearman partial correlations between deviation scores and SCL-90-R syndromes and controlled for covariates including age, sex, scanner site, FD, DVARS, number of scrubbed volumes and eTIV. P-values were corrected across all network-by-syndrome comparisons using BH-FDR. Results are reported in eResults 5.

### eResults

#### **eResults 1.** *Mean Network Deviation Scores of Clinical vs. Non-Clinical Groups Across Networks: a Transdiagnostic Approach*

We observed significant group effects in the visual, somatomotor, ventral attention, limbic, and frontoparietal network, with Hedges’ g ranging from 0.01 to 0.22. Compared with the non-clinical group, the clinical group showed lower-than-expected FC in the visual, somatomotor, limbic, and frontoparietal network but higher-than-expected FC in the ventral attention network (eFigure 7). For detailed statistical report see eTable 4 and eTable 5.

#### **eResults 2.** *Associations With Psychopathology*

Partial correlations between network deviation scores and the 90 SCL-90-R items (630 network-item pairs) are shown in eFigure 8. Associations were small ($r = -0.11$ to $0.07$), and 44 pairs (7%) remained significant after false discovery rate correction ( $p < .05$; 42 negative, 2 positive). Most involved the Somatomotor network (25 pairs), followed by the Frontoparietal (8), Visual (4), Limbic (4), Ventral Attention (2), and Default Mode (1) networks; none involved the Dorsal Attention network. The strongest association was observed between Somatomotor deviation scores and item 70 (“Feeling uneasy in crowds, such as shopping or at a movie”/“Abneigung gegen Menschenmengen, z.B. beim Einkaufen oder im Kino”; $r = -0.11$; $p < .001$). Across items, higher symptom severity was generally accompanied by lower deviation scores. In the Somatomotor (negative for 87 of 90 items), Frontoparietal (85), Default Mode (79), Visual (77), and Limbic (77) networks. The Ventral Attention network showed the opposite direction for most items (82 of 90 positive), and Dorsal Attention correlations were close to zero.

#### **eResults 3.** *Network Deviation Scores by Medication Status in the Clinical Sample*

Medication status was not associated with deviation scores in six of seven networks (all $|g| \leq 0.09$; all $p_{FDR} > .05$). In the somatomotor network, medicated individuals showed slightly lower deviation scores ($g = -0.24$; $p_{FDR} < .001$). See eFigure 15 and eTable 8.

#### **eResults 4.** *Comparison between Deviation Scores and Raw Scores*

Deviation scores and covariate-adjusted raw FC yielded similar group effects (eFigure 9). In the non-clinical vs clinical comparison, five networks were FDR-significant for deviation scores and four for raw FC ($\theta = 1$; 1-sided permutation $P = .007$); across diagnostic groups, six and seven networks, respectively ($\theta = -1$; $P = .99$). Absolute Hedges’ g ranged from 0.01 to 0.22 for deviation scores and from 0.00 to 0.21 for raw FC. Paired differences (deviation minus raw) ranged from -0.020 to 0.032 (mean, 0.001). The 95% CIs excluded zero in three networks (higher for deviation scores in the somatomotor and limbic networks, higher for raw FC in the visual network), but all lay within the equivalence margins of $\pm 0.10$ and $\pm 0.05$ (eFigure 12A).

Partial $\eta^2$ for diagnosis ranged from 0.004 to 0.017 for deviation scores and from 0.005 to 0.015 for raw FC. Differences ranged from -0.001 to 0.003, with 95% CIs excluding 0 in four networks (higher for deviation scores in the somatomotor, limbic, and default mode networks; higher for raw FC in the visual network; eFigure 12B).

Symptom associations of raw FC (eFigures 10,11) were similar (mean absolute r, deviation vs raw: syndrome level, 0.040 vs 0.038; $\Delta = 0.002$; item level, 0.031 vs 0.030; $\Delta = 0.001$; eFigure 10,11). Patterns across networks and scales were highly consistent. Overall, deviation scores did not yield larger group-level effects or stronger symptom associations than covariate-adjusted raw FC.

#### **eResults 5.** *Sensitivity Analysis for Intracranial Volume*

To assess the potential influence of intracranial volume on the observed associations, estimated total intracranial volume (eTIV) was additionally included as a covariate in the partial correlation analyses between network deviation scores and psychopathology dimensions. As shown in eFigure 14, the results remained largely unchanged, suggesting that the observed associations were not substantially influenced by intracranial volume.

### eTables

**eTable 1.** *Demographic and Clinical Characteristics of the MACS Cohort*

| ***Diagnosis*** | **Non-clinical Individuals** | ***MDD*** | ***ANX+MDD*** | ***BD*** | ***SSD*** |
| --- | --- | --- | --- | --- | --- |
| N | 928 | 736 | 230 | 137 | 133 |
| Age, mean [SD] | 35.03 [13.42] | 36.52 [13.41] | 33.18 [11.75] | 39.43 [12.01] | 36.65 [11.42] |
| Female, n (%) | 594 (64.0%) | 476 (64.7%) | 160 (69.6%) | 69 (50.4%) | 61 (45.9%) |
| Age of onset, mean [SD] | NA | 26.13 [12.46] | 20.94 [9.91] | 22.86 [10.36] | 22.12 [8.58] |
| Number of hospitalizations | 0.00 [0.03] | 1.48 [1.92] | 1.47 [1.82] | 3.38 [2.84] | 4.23 [3.59] |
| Somatization | 3.68 [3.69] | 8.94 [7.23] | 12.09 [7.53] | 8.33 [7.88] | 8.65 [7.01] |
| Obsessive-compulsive | 3.44 [3.60] | 12.27 [7.85] | 15.38 [7.76] | 11.35 [7.74] | 11.48 [7.30] |
| Interpersonal Sensitivity | 2.68 [3.35] | 9.71 [7.27] | 13.61 [7.89] | 8.20 [6.52] | 9.95 [7.49] |
| Depression | 3.98 [5.14] | 18.18 [12.03] | 22.87 [11.45] | 15.20 [11.11] | 14.70 [9.86] |
| Anxiety | 1.71 [2.49] | 7.39 [6.70] | 11.80 [7.88] | 7.42 [6.61] | 8.73 [7.39] |
| Anger-hostility | 1.25 [1.87] | 4.20 [4.03] | 5.48 [4.25] | 3.55 [3.55] | 2.98 [3.31] |
| Paranoid Ideation | 1.28 [2.01] | 4.55 [4.35] | 6.12 [4.77] | 4.20 [4.26] | 5.97 [4.89] |
| Phobic Anxiety | 0.44 [1.05] | 3.06 [3.87] | 6.03 [5.69] | 3.05 [3.98] | 4.95 [5.27] |
| Psychoticism | 1.14 [2.01] | 5.34 [5.09] | 7.67 [5.83] | 4.62 [5.05] | 7.44 [6.23] |
| Sum of complementary Items | 2.05 [2.29] | 6.08 [4.27] | 7.68 [4.79] | 6.09 [4.64] | 5.56 [4.29] |
| Global Severity Index | 0.24 [0.25] | 0.90 [0.59] | 1.22 [0.60] | 0.81 [0.57] | 0.90 [0.57] |
| Positive Symptom Total | 17.02 [13.50] | 43.06 [19.22] | 53.09 [17.44] | 41.08 [9.75] | 44.91 [19.64] |
| Positive Symptom Distress | 1.16 [0.31] | 1.73 [0.54] | 1.97 [0.53] | 1.63 [0.51] | 1.69 [0.52] |

*Note.* MDD = major depressive disorder; ANX+MDD = anxiety disorder with comorbid MDD; BD = bipolar disorder; SSD = schizophrenia-spectrum disorder. SD = Standard Deviation, NA = not applicable.

**eTable 2.** *Resting-State Functional MRI Acquisition Parameters by Dataset and Site*

| Dataset | Site or Protocol | Scanner | Field Strength, T | TR/TE, ms | Flip Angle, ° | Voxel Size, mm | Slices, No. | Volumes, No. | Instruction |
|---|---|---|---|---|---|---|---|---|---|
| **MACS Cohort** | | | | | | | | | |
| MACS | Marburg_pre, Marburg_post | Siemens Tim Trio | 3 | 2000/30 | 90 | 3.28 × 3.28 × 4.18 | 33 | 237 | Eyes closed |
| | Münster | Siemens Prisma | 3 | 2000/29 | 90 | 3.28 × 3.28 × 4.18 | 33 | 237 | Eyes closed |
| **Reference Cohort** | | | | | | | | | |
| ABIDE | Caltech | Siemens Verio | 3 | 2000/30 | 75 | 3.5 × 3.5 × 3.5 | 34 | 150 | Eyes closed |
| | CMU | Siemens Verio | 3 | 2000/30 | 73 | 3.0 × 3.0 × 3.0 | 28 | 240 | Eyes closed |
| | KKI | Philips Achieva | 3 | 2500/30 | 75 | 3.0 × 3.0 × 3.0 | 47 | 156 | Fixation |
| | Leuven | Philips Intera | 3 | 1667/33 | 90 | 3.6 × 3.6 × 4.0 | 32 | 250 | Fixation |
| | MaxMun | Siemens Verio | 3 | 3000/30 | 80 | 3.0 × 3.0 × 3.0 | 40 | 120 or 200 | Fixation |
| | NYU | Siemens Allegra | 3 | 2000/15 | 90 | 3.0 × 3.0 × 4.0 | 33 | 180 | Fixation |
| | Olin | Siemens Allegra | 3 | 1500/27 | 60 | 3.4 × 3.4 × 4.0 | 29 | 210 | Fixation |
| | Pitt | Siemens Allegra | 3 | 1500/25 | 70 | 3.1 × 3.1 × 4.0 | 29 | 200 | Eyes closed |
| | SBL | Philips Intera | 3 | 2200/30 | 80 | 2.75 × 2.75 × 2.72 | 38 | 200 | Eyes closed |
| | SDSU | GE MR750 | 3 | 2000/30 | 90 | 3.4 × 3.4 × 3.4 | 41 | 180 | Fixation |
| | Trinity | Philips Achieva | 3 | 2000/28 | 90 | 3.0 × 3.0 × 3.5 | 38 | 150 | Eyes closed |

| Dataset | Site or Protocol | Scanner | Field Strength, T | TR/TE, ms | Flip Angle, ° | Voxel Size, mm | Slices, No. | Volumes, No. | Instruction |
| --- | --- | --- | --- | --- | --- | --- | --- | --- | --- |
| | UCLA | Siemens Tim Trio | 3 | 3000/28 | 90 | 3.0 × 3.0 × 4.0 | 34 | 120 | Fixation |
| | UM | GE Signa | 3 | 2000/30 | 90 | 3.44 × 3.44 × 3.0 | 40 | 300 | Fixation |
| | USM | Siemens Tim Trio | 3 | 2000/28 | 90 | 3.4 × 3.4 × 3.0 | 40 | 240 | Eyes closed |
| | Yale | Siemens Tim Trio | 3 | 2000/25 | 60 | 3.4 × 3.4 × 4.0 | 34 | 200 | Eyes closed |
| ABIDE II | BNI | Philips Ingenia | 3 | 3000/25 | 80 | 3.75 × 3.75 × 4.00 | 50 | 120 | Eyes closed |
| | EMC | GE MR750 | 3 | 2000/30 | 85 | 3.6 × 3.6 × 4.0 | 37 | 160 | Eyes closed |
| | ETH | Philips Achieva | 3 | 2000/25 | 90 | 3.0 × 3.1 × 3.0 | 40 | 210 | Fixation |
| | GU | Siemens Tim Trio | 3 | 2000/30 | 90 | 3.0 × 3.0 × 2.5 | 43 | 154 | Eyes open |
| | IP | Philips Achieva Ds | 1.5 | 2700/45 | 90 | 3.60 × 3.70 × 4.00 | 32 | 85 | Eyes closed |
| | IU | Siemens Tim Trio | 3 | 813/28 | 60 | 3.4 × 3.4 × 3.4 | 42 | 433 | Eyes open |
| | KKI | Philips Achieva | 3 | 2500/30 | 75 | 3.0 × 3.0 × 3.0 | 47 | 156 | Fixation |
| | NYU1 | Siemens Allegra | 3 | 2000/15 | 90 | 3.0 × 3.0 × 4.0 | 33 | 180 | Fixation |
| | OHSU | Siemens Tim Trio | 3 | 2500/30 | 90 | 3.75 × 3.75 × 3.80 | 36 | 120 | Fixation |
| | ONRC | Siemens Skyra | 3 | 475/30 | 60 | 3.00 × 3.00 × 3.00 | 48 | 947 | Fixation |
| | SDSU | GE MR750 | 3 | 2000/30 | 90 | 3.4 × 3.4 × 3.4 | 41 | 180 | Fixation |
| | TCD | Philips Achieva | 3 | 2000/27 | 90 | 3.0 × 3.0 × 3.2 | 37 | 210 | Fixation |
| | UCD | Siemens Tim Trio | 3 | 2000/24 | 90 | 3.5 × 3.5 × 4.0 | 36 | 460 | Eyes open |

| Dataset | Site or Protocol | Scanner | Field Strength, T | TR/TE, ms | Flip Angle, ° | Voxel Size, mm | Slices, No. | Volumes, No. | Instruction |
| --- | --- | --- | --- | --- | --- | --- | --- | --- | --- |
| | UCLA | Siemens Tim Trio | 3 | 3000/28 | 90 | 3.00 × 3.00 × 4.00 | 34 | 120 | Fixation |
| | USM | Siemens Tim Trio | 3 | 2000/28 | 90 | 3.4 × 3.4 × 3.0 | 40 | 240 | Eyes open |
| | Miami | GE Healthcare | 3 | 2000/30 | 75 | 3.4 × 3.4 × 3.0 | 42 | 290 | Eyes closed |
| ADHD-200 | Brown | Siemens Tim Trio | 3 | 2000/30 | 90 | 3.0 × 3.0 × 3.0 | 35 | 160 | Eyes open |
| | KKI | Philips Achieva | 3 | 2500/30 | 75 | 3.0 × 3.1 × 3.0 | 47 | 128 | Fixation |
| | Nijmegen | Siemens Avanto | 3 | 1960/40 | 80 | 3.5 × 3.5 × 3.0 | 37 | 266 | Eyes closed |
| | NYU | Siemens Allegra | 3 | 2000/15 | 90 | 3.0 × 3.0 × 4.0 | 33 | 180 | Eyes closed |
| | OHSU | Siemens Tim Trio | 3 | 2500/30 | 90 | 3.8 × 3.8 × 3.8 | 36 | 82 | Fixation |
| | Beijing | Siemens Tim Trio | 3 | 2000/30 | 90 | 3.1 × 3.1 × 3.5 | 33 | 240 | Fixation |
| | Pitt | Siemens Tim Trio | 3 | 1500/29 | 70 | 3.1 × 3.1 × 4.0 | 29 | 200 | Eyes closed |
| | WashU | Siemens Tim Trio | 3 | 2500/27 | 90 | 4.0 × 4.0 × 4.0 | 32 | 5 | Fixation |
| B-SNIP | Baltimore | Siemens TrioTim | 3 | 2210/30 | 70 | 3.4 × 3.4 × 3.0 | 36 | NR | Fixation |
| | Hartford | Siemens Allegra | 3 | 1500/27 | 70 | 3.4 × 3.4 × 5.0 | 29 | NR | Fixation |
| | Boston | GE Signa HDx | 3 | 3000/27 | 60 | 3.4 × 3.4 × 5.0 | 30 | NR | Fixation |

| Dataset | Site or Protocol | Scanner | Field Strength, T | TR/TE, ms | Flip Angle, ° | Voxel Size, mm | Slices, No. | Volumes, No. | Instruction |
| --- | --- | --- | --- | --- | --- | --- | --- | --- | --- |
| B-SNIP2 | Hartford | Siemens Skyra | 3 | 2000/30 | 60 | 3.5 × 3.5 × 4.0 | 30 | NR | Fixation |
| | Dallas | Philips Achieva | 3 | 2000/30 | 60 | 3.5 × 3.5 × 4.0 | 30 | NR | Fixation |
| | Chicago | GE Signa HDx | 3 | 2000/30 | 60 | 3.5 × 3.5 × 4.0 | 30 | NR | Fixation |
| | Boston | GE Signa HDx | 3 | 2000/30 | 60 | 3.5 × 3.5 × 4.0 | 30 | NR | Fixation |
| | Georgia | GE HDx | 3 | 2000/30 | 60 | 3.4 × 3.4 × 5.0 | 30 | NR | Fixation |
| BrainGluSchi | University of New Mexico | Siemens Magnetom TrioTim syngo MR B17 | 3 | 2000/29 | 75 | 3.8 × 3.8 × 3.5 | 33 | 150 | Fixation |
| BrainLat | AR | Philips Achieva | 1.5 | 2777/46 | 90 | 4.0 × 4.0 × 4.0 | 49 | NR | Fixation |
| | CLB | Siemens Skyra | 3 | 2660/30 | 90 | 3.0 × 3.0 × 3.0 | 46 | NR | Fixation |
| | COA | Philips Achieva | 3 | 4000/30 | 90 | 3.0 × 3.0 × 3.0 | 40 | NR | Fixation |
| | COB | Philips Achieva | 3 | 3000/30 | 90 | 3.0 × 3.0 × 3.0 | 48 | NR | Fixation |
| CNP | Single protocol | Siemens Trio | 3 | 2000/30 | 90 | 3.0 × 3.0 × 4.0 | 34 | NR | Eyes open |
| COBRE | Single protocol | Siemens Tim Trio | 3 | 2000/29 | 75 | 3.75 × 3.75 × 4.55 | 33 | NR | Eyes open |
| HBN | Staten Island | Siemens Avanto | 1.5 | 1450/40 | 55 | 2.5 × 2.5 × 2.5 | 54 | NR | Eyes open |
| | Rutgers University | Siemens Tim Trio | 3 | 800/30 | 31 | 2.4 × 2.4 × 2.4 | 60 | NR | Eyes open |
| | Citigroup Cornell Brain Imaging Center | Siemens Prisma | 3 | 800/30 | 31 | 2.4 × 2.4 × 2.4 | 60 | NR | Eyes open |

| Dataset | Site or Protocol | Scanner | Field Strength, T | TR/TE, ms | Flip Angle, ° | Voxel Size, mm | Slices, No. | Volumes, No. | Instruction |
| --- | --- | --- | --- | --- | --- | --- | --- | --- | --- |
| HCP Depression | Single protocol | Siemens Prisma | 3 | 800/37 | 52 | 2.0 × 2.0 × 2.0 | 72 | 420 | Fixation |
| MTA | Single protocol | Siemens TrioTim syngo MR B17 | 3 | 2000/30 | 77 | 3.4 × 3.4 × 4.0 | 32 | 180 | NR |
| NIFD | Single protocol | Siemens | 3 | 2000/27 | 90 | 2.5 × 2.5 × 3.0 | NR | NR | Eyes closed |
| NKI-Enhanced | Protocol 1 | Siemens Tim Trio | 3 | 645/30 | 60 | 3.0 × 3.0 × 3.0 | 40 | 900 | NR |
| | Protocol 2 | Siemens Tim Trio | 3 | 1400/30 | 65 | 2.0 × 2.0 × 2.0 | 64 | 404 | NR |
| | Protocol 3 | Siemens Tim Trio | 3 | 2500/30 | 80 | 3.0 × 3.0 × 3.0 | 38 | 120 | NR |
| NMorphCH | Single protocol | Siemens Trio | 3 | 2200/20 | 90 | 3.0 × 3.0 × 3.0 | 36 | NR | NR |
| OASIS3 | Protocol 1 | Siemens Tim Trio | 3 | 2200/27 | 90 | 4.0 × 4.0 × 4.0 | NR | NR | Eyes open |
| | Protocol 2 | Siemens Vida | 3 | 3000/30 | 80 | 3.3 × 3.3 × 3.3 | NR | NR | Eyes open |
| | Protocol 3 | Siemens Biograph mMR | 3 | 2200/27 | 90 | 4.0 × 4.0 × 4.0 | NR | NR | Eyes open |
| OCD-Pediatric | University of Michigan | Siemens Verio | 3 | 2600/29 | 90 | 2.0 × 2.0 × 3.0 | NR | 260 | Eyes open |
| | Wayne State University | Siemens Verio | 3 | 2600/29 | 90 | 2.0 × 2.0 × 3.0 | NR | 260 | Eyes open |
| OCD-Task | Single protocol | GE Signa | 3 | 850/25 | 60 | 2.0 × 2.0 × 2.0 | 66 | NR | Fixation |
| OpenPain Brain | Cambridge, UK | Siemens Magnetom Trio | 3 | 2000/30 | 78 | NR | 32 | 300 | Fixation |

| Dataset | Site or Protocol | Scanner | Field Strength, T | TR/TE, ms | Flip Angle, ° | Voxel Size, mm | Slices, No. | Volumes, No. | Instruction |
|---|---|---|---|---|---|---|---|---|---|
| | Osaka, Japan | Siemens Magnetom Trio | 3 | 2500/30 | 80 | NR | 41 | 234 | Fixation |
| OpenPain PL | Single protocol | Siemens Magnetom Prisma | 3 | 555/22 | 47 | 2.0 × 2.0 × 2.0 | 64 | 1110 | Eyes open |
| Yoneyama (Parkinson disease) | Single protocol | Siemens Magnetom Verio | 3 | 2500/30 | 80 | 3.0 × 3.0 × 3.0 | 39 | NR | Eyes closed |
| SRPBS1600 | SWA | Siemens Verio | 3 | 2500/30 | 80 | 3.3 × 3.3 × 3.2 | 40 | 244 | Fixation |
| | HUH | GE Signa HDxt | 3 | 2000/27 | 90 | 4.0 × 4.0 × 4.0 | 32 | 143 | Fixation |
| | HRC | GE Signa HDxt | 3 | 2000/27 | 90 | 4.0 × 4.0 × 4.0 | 32 | 143 | Fixation |
| | HKH | Siemens Spectra | 3 | 2700/31 | 90 | 3.0 × 3.0 × 3.0 | 38 | 107 | Fixation |
| | COI | Siemens Verio.Dot | 3 | 2500/30 | 80 | 3.3 × 3.3 × 3.2 | 40 | 240 | Fixation |
| | KUT | Siemens Tim Trio | 3 | 2500/30 | 80 | 3.3 × 3.3 × 3.2 | 40 | 240 | Fixation |
| | KTT | Siemens Trio | 3 | 2500/30 | 80 | 4.0 × 4.0 × 4.0 | 30 | 177 | Fixation |
| | UTO | GE MR750w | 3 | 2500/30 | 80 | 3.3 × 3.3 × 3.2 | 40 | 240 | Fixation |
| | ATV | Siemens Verio | 3 | 2500/30 | 80 | 3.3 × 3.3 × 3.2 | 39 | 240 | Fixation |
| | ATT | Siemens Tim Trio | 3 | 2500/30 | 80 | 3.3 × 3.3 × 3.2 | 39 or 40 | 240 | Fixation |

| Dataset | Site or Protocol | Scanner | Field Strength, T | TR/TE, ms | Flip Angle, ° | Voxel Size, mm | Slices, No. | Volumes, No. | Instruction |
| --- | --- | --- | --- | --- | --- | --- | --- | --- | --- |
| | OSU, NKN | Siemens Tim Trio | 3 | 2500/30 | 80 | 3.3 × 3.3 × 3.2 | 40 | 240 | Fixation |
| | CIN | Siemens Tim Trio | 3 | 2500/30 | 80 | 3.3 × 3.3 × 3.2 | 41 | 240 | Fixation |
| NEUROCON | Single protocol | Siemens Avanto | 1.5 | 3480/50 | 90 | 3.8 × 3.8 × 5.0 | NR | 137 | Eyes closed |
| Tao Wu (Parkinson disease) | Single protocol | Siemens Magnetom Trio | 3 | 2000/40 | 90 | 4.0 × 4.0 × 5.0 | 28 | 239 | Eyes closed |

*Note.* FA indicates flip angle; NR, not reported; TE, echo time; TR, repetition time.

**eTable 3.** *Model Performance and Calibration in the Reference Test Set and the MACS Evaluation Set*

| Network | Explained Variance | MSLL | Skewness | Kurtosis |
| --- | --- | --- | --- | --- |
| $REF_{Test}$ | | | | |
| Visual | 0.13 | -0.07 | 0.429 | 0.433 |
| Somatomotor | 0.21 | -0.15 | 0.761 | 1.372 |
| Dorsal attention | 0.17 | -0.07 | 0.541 | 0.628 |
| Ventral attention | 0.22 | -0.11 | 0.574 | 0.438 |
| Limbic | 0.25 | -0.12 | 1.126 | 3.074 |
| Frontoparietal | 0.17 | -0.08 | 0.503 | 1.564 |
| Default mode | 0.21 | -0.10 | 0.513 | 1.084 |
| $MACS_{Eval}$ | | | | |
| Visual | 0.02 | 0.04 | 0.835 | 1.561 |
| Somatomotor | -0.03 | 0.07 | 0.842 | 0.938 |
| Dorsal attention | 0.05 | 0.08 | 0.741 | 1.153 |
| Ventral attention | 0.04 | 0.07 | 0.558 | 0.573 |
| Limbic | -0.01 | 0.08 | 0.881 | 1.243 |
| Frontoparietal | -0.02 | 0.20 | 0.654 | 0.663 |
| Default mode | 0.02 | 0.11 | 0.417 | 0.523 |

*Note*. Deviation scores were evaluated for their distributional characteristics. $REF_{Test}$ = Sample of non-clinical individuals of the reference cohort; $MACS_{Eval}$ = Sample of non-clinical individuals of the Marburg-Münster Affective Disorder Cohort Study (MACS) to evaluate model performance.

**eTable 4.** *ANCOVA Results: Non-clinical vs. Clinical Individuals*

| Network | F | p | $p_{FDR}$ | sig |
| --- | --- | --- | --- | --- |
| Vis | 6.496 | 0.011 | 0.015 | * |
| SomMot | 27.380 | < .001 | < .001 | *** |
| DorsAttn | 0.917 | 0.338 | 0.395 | |
| VentAttn | 8.538 | 0.004 | 0.012 | * |
| Limbic | 6.691 | 0.010 | 0.015 | * |
| Frontoparietal | 6.545 | 0.011 | 0.015 | * |
| Default | 0.040 | 0.841 | 0.841 | |

**eTable 5.** *Post Hoc Comparison: Non-clinical vs. Clinical Individuals*

| Network | Non-Clinical | | clinical | | T | dof | P | Hedges’ g |
| --- | --- | --- | --- | --- | --- | --- | --- | --- |
| | **Mean** | **SD** | **Mean** | **SD** | | | | |
| **Vis** | 0.06 | 0.91 | -0.04 | 0.94 | 2.52 | 2030.88 | 0.012 | 0.109 |
| **SomMot** | 0.11 | 0.94 | -0.09 | 0.84 | 5.06 | 1873.27 | < .001 | 0.223 |
| **DorsAttn** | -0.03 | 1.10 | 0.02 | 1.18 | -0.95 | 2059.32 | 0.342 | -0.041 |
| **VentAttn** | -0.07 | 0.98 | 0.06 | 1.09 | -2.91 | 2087.76 | 0.004 | -0.125 |
| **Limbic** | 0.07 | 1.11 | -0.05 | 1.10 | 2.54 | 1992.00 | 0.011 | 0.110 |
| **Fronto-parietal** | 0.08 | 1.23 | -0.06 | 1.26 | 2.52 | 2014.02 | 0.012 | 0.109 |
| **Default** | 0.01 | 1.19 | -0.00 | 1.25 | 0.20 | 2043.14 | 0.843 | 0.009 |

**eTable 6.** *ANCOVA Results: Diagnostic Groups*

| Network | F | p | $P_{FDR}$ | $\eta p^2$ | sig |
| --- | --- | --- | --- | --- | --- |
| **Vis** | 4.307 | 0.002 | 0.003 | 0.008 | ** |
| **SomMot** | 9.381 | < .001 | < .001 | 0.017 | *** |
| **DorsAttn** | 4.060 | 0.003 | 0.003 | 0.007 | ** |
| **VentAttn** | 4.030 | 0.003 | 0.003 | 0.007 | ** |
| **Limbic** | 4.304 | 0.002 | 0.003 | 0.008 | ** |
| **Frontoparietal** | 2.062 | 0.083 | 0.083 | 0.004 | |
| **Default** | 6.875 | < .001 | < .001 | 0.013 | *** |

**eTable 7.** *Post-Hoc Comparisons: Diagnostic Groups*

| ***Network*** | ***A*** | ***B*** | ***A*** | | ***B*** | | ***T*** | ***dof*** | $P_{FDR}$ | ***Hedges’ g*** |
|---|---|---|---|---|---|---|---|---|---|---|
| | | | ***mean*** | ***std*** | ***mean*** | ***std*** | | | | |
| ***Vis*** | *Non-clinical* | *MDD* | *0.06* | *0.91* | *0.00* | *0.94* | *1.20* | *1554.23* | *0.33* | *0.06* |
| ***Vis*** | *Non-clinical* | *ANX+MDD* | *0.06* | *0.91* | *-0.14* | *0.92* | *3.00* | *349.42* | *0.02* | *0.22* |
| ***Vis*** | *Non-clinical* | *BD* | *0.06* | *0.91* | *0.05* | *0.91* | *0.12* | *178.68* | *0.91* | *0.01* |
| ***Vis*** | *Non-clinical* | *SSD* | *0.06* | *0.91* | *-0.22* | *1.00* | *2.98* | *164.67* | *0.02* | *0.30* |
| ***Vis*** | *MDD* | *ANX+MDD* | *0.00* | *0.94* | *-0.14* | *0.92* | *2.11* | *390.71* | *0.07* | *0.16* |
| ***Vis*** | *MDD* | *BD* | *0.00* | *0.94* | *0.05* | *0.91* | *-0.54* | *194.00* | *0.66* | *-0.05* |
| ***Vis*** | *MDD* | *SSD* | *0.00* | *0.94* | *-0.22* | *1.00* | *2.34* | *176.33* | *0.06* | *0.23* |
| ***Vis*** | *ANX+MDD* | *BD* | *-0.14* | *0.92* | *0.05* | *0.91* | *-1.96* | *287.97* | *0.09* | *-0.21* |
| ***Vis*** | *ANX+MDD* | *SSD* | *-0.14* | *0.92* | *-0.22* | *1.00* | *0.68* | *255.89* | *0.62* | *0.08* |
| ***Vis*** | *BD* | *SSD* | *0.05* | *0.91* | *-0.22* | *1.00* | *2.27* | *263.69* | *0.06* | *0.28* |
| ***SomMot*** | *Non-clinical* | *MDD* | *0.11* | *0.94* | *-0.03* | *0.84* | *3.26* | *1634.19* | *0.00* | *0.16* |
| ***SomMot*** | *Non-clinical* | *ANX+MDD* | *0.11* | *0.94* | *-0.23* | *0.81* | *5.49* | *396.62* | $< .001$ | *0.37* |
| ***SomMot*** | *Non-clinical* | *BD* | *0.11* | *0.94* | *-0.07* | *0.85* | *2.26* | *188.67* | *0.05* | *0.19* |
| ***SomMot*** | *Non-clinical* | *SSD* | *0.11* | *0.94* | *-0.17* | *0.84* | *3.51* | *182.59* | *0.00* | *0.30* |
| ***SomMot*** | *MDD* | *ANX+MDD* | *-0.03* | *0.84* | *-0.23* | *0.81* | *3.16* | *398.72* | *0.00* | *0.23* |
| ***SomMot*** | *MDD* | *BD* | *-0.03* | *0.84* | *-0.07* | *0.85* | *0.44* | *190.01* | *0.66* | *0.04* |
| ***SomMot*** | *MDD* | *SSD* | *-0.03* | *0.84* | *-0.17* | *0.84* | *1.70* | *183.89* | *0.13* | *0.16* |
| ***SomMot*** | *ANX+MDD* | *BD* | *-0.23* | *0.81* | *-0.07* | *0.85* | *-1.78* | *275.08* | *0.13* | *-0.19* |

| ***Network*** | ***A*** | ***B*** | ***A*** | | ***B*** | | ***T*** | ***dof*** | $P_{FDR}$ | ***Hedges’ g*** |
| --- | --- | --- | --- | --- | --- | --- | --- | --- | --- | --- |
| | | | ***mean*** | ***std*** | ***mean*** | ***std*** | | | | |
| ***SomMot*** | *ANX+MDD* | *SSD* | *-0.23* | *0.81* | *-0.17* | *0.84* | *-0.67* | *267.02* | *0.56* | *-0.07* |
| ***SomMot*** | *BD* | *SSD* | *-0.07* | *0.85* | *-0.17* | *0.84* | *0.97* | *267.89* | *0.41* | *0.12* |
| ***DorsAttn*** | *Non-clinical* | *MDD* | *-0.03* | *1.10* | *0.05* | *1.19* | *-1.35* | *1521.15* | *0.29* | *-0.07* |
| ***DorsAttn*** | *Non-clinical* | *ANX+MDD* | *-0.03* | *1.10* | *0.04* | *1.18* | *-0.75* | *334.07* | *0.50* | *-0.06* |
| ***DorsAttn*** | *Non-clinical* | *BD* | *-0.03* | *1.10* | *-0.32* | *1.00* | *3.19* | *188.69* | *0.01* | *0.27* |
| ***DorsAttn*** | *Non-clinical* | *SSD* | *-0.03* | *1.10* | *0.17* | *1.22* | *-1.80* | *164.15* | *0.15* | *-0.18* |
| ***DorsAttn*** | *MDD* | *ANX+MDD* | *0.05* | *1.19* | *0.04* | *1.18* | *0.14* | *383.23* | *0.89* | *0.01* |
| ***DorsAttn*** | *MDD* | *BD* | *0.05* | *1.19* | *-0.32* | *1.00* | *3.88* | *214.43* | *0.00* | *0.32* |
| ***DorsAttn*** | *MDD* | *SSD* | *0.05* | *1.19* | *0.17* | *1.22* | *-1.09* | *179.65* | *0.37* | *-0.10* |
| ***DorsAttn*** | *ANX+MDD* | *BD* | *0.04* | *1.18* | *-0.32* | *1.00* | *3.11* | *324.70* | *0.01* | *0.32* |
| ***DorsAttn*** | *ANX+MDD* | *SSD* | *0.04* | *1.18* | *0.17* | *1.22* | *-1.04* | *268.30* | *0.37* | *-0.11* |
| ***DorsAttn*** | *BD* | *SSD* | *-0.32* | *1.00* | *0.17* | *1.22* | *-3.65* | *254.30* | *0.00* | *-0.45* |
| ***VentAttn*** | *Non-clinical* | *MDD* | *-0.07* | *0.98* | *0.07* | *1.07* | *-2.74* | *1508.10* | *0.03* | *-0.14* |
| ***VentAttn*** | *Non-clinical* | *ANX+MDD* | *-0.07* | *0.98* | *-0.02* | *1.08* | *-0.70* | *329.37* | *0.60* | *-0.06* |
| ***VentAttn*** | *Non-clinical* | *BD* | *-0.07* | *0.98* | *-0.06* | *1.12* | *-0.17* | *168.54* | *0.87* | *-0.02* |
| ***VentAttn*** | *Non-clinical* | *SSD* | *-0.07* | *0.98* | *0.25* | *1.11* | *-3.18* | *163.12* | *0.02* | *-0.32* |
| ***VentAttn*** | *MDD* | *ANX+MDD* | *0.07* | *1.07* | *-0.02* | *1.08* | *1.04* | *381.28* | *0.43* | *0.08* |
| ***VentAttn*** | *MDD* | *BD* | *0.07* | *1.07* | *-0.06* | *1.12* | *1.19* | *185.82* | *0.39* | *0.11* |
| ***VentAttn*** | *MDD* | *SSD* | *0.07* | *1.07* | *0.25* | *1.11* | *-1.75* | *179.65* | *0.16* | *-0.17* |

| ***Network*** | ***A*** | ***B*** | ***A*** | | ***B*** | | ***T*** | ***dof*** | $\boldsymbol{P_{FDR}}$ | ***Hedges’ g*** |
| --- | --- | --- | --- | --- | --- | --- | --- | --- | --- | --- |
| | | | ***mean*** | ***std*** | ***mean*** | ***std*** | | | | |
| ***VentAttn*** | *ANX+MDD* | *BD* | *-0.02* | *1.08* | *-0.06* | *1.12* | *0.32* | *278.22* | *0.83* | *0.04* |
| ***VentAttn*** | *ANX+MDD* | *SSD* | *-0.02* | *1.08* | *0.25* | *1.11* | *-2.23* | *269.67* | *0.07* | *-0.24* |
| ***VentAttn*** | *BD* | *SSD* | *-0.06* | *1.12* | *0.25* | *1.11* | *-2.25* | *267.87* | *0.07* | *-0.27* |
| ***Limbic*** | *Non-clinical* | *MDD* | *0.07* | *1.11* | *-0.03* | *1.07* | *1.84* | *1596.95* | *0.13* | *0.09* |
| ***Limbic*** | *Non-clinical* | *ANX+MDD* | *0.07* | *1.11* | *-0.25* | *1.04* | *4.11* | *367.66* | *< .001* | *0.29* |
| ***Limbic*** | *Non-clinical* | *BD* | *0.07* | *1.11* | *0.08* | *1.16* | *-0.06* | *174.59* | *0.95* | *-0.01* |
| ***Limbic*** | *Non-clinical* | *SSD* | *0.07* | *1.11* | *0.03* | *1.25* | *0.35* | *162.70* | *0.83* | *0.04* |
| ***Limbic*** | *MDD* | *ANX+MDD* | *-0.03* | *1.07* | *-0.25* | *1.04* | *2.78* | *392.33* | *0.02* | *0.21* |
| ***Limbic*** | *MDD* | *BD* | *-0.03* | *1.07* | *0.08* | *1.16* | *-0.99* | *181.98* | *0.54* | *-0.10* |
| ***Limbic*** | *MDD* | *SSD* | *-0.03* | *1.07* | *0.03* | *1.25* | *-0.50* | *168.57* | *0.83* | *-0.05* |
| ***Limbic*** | *ANX+MDD* | *BD* | *-0.25* | *1.04* | *0.08* | *1.16* | *-2.71* | *262.43* | *0.02* | *-0.30* |
| ***Limbic*** | *ANX+MDD* | *SSD* | *-0.25* | *1.04* | *0.03* | *1.25* | *-2.16* | *236.44* | *0.08* | *-0.25* |
| ***Limbic*** | *BD* | *SSD* | *0.08* | *1.16* | *0.03* | *1.25* | *0.32* | *264.80* | *0.83* | *0.04* |
| ***Frontoparietal*** | *Non-clinical* | *MDD* | *0.08* | *1.23* | *-0.03* | *1.20* | *1.78* | *1593.95* | *0.25* | *0.09* |
| ***Frontoparietal*** | *Non-clinical* | *ANX+MDD* | *0.08* | *1.23* | *-0.10* | *1.27* | *1.94* | *343.92* | *0.25* | *0.14* |
| ***Frontoparietal*** | *Non-clinical* | *BD* | *0.08* | *1.23* | *-0.16* | *1.46* | *1.80* | *165.90* | *0.25* | *0.19* |
| ***Frontoparietal*** | *Non-clinical* | *SSD* | *0.08* | *1.23* | *-0.04* | *1.29* | *0.99* | *168.44* | *0.66* | *0.10* |
| ***Frontoparietal*** | *MDD* | *ANX+MDD* | *-0.03* | *1.20* | *-0.10* | *1.27* | *0.78* | *366.15* | *0.69* | *0.06* |
| ***Frontoparietal*** | *MDD* | *BD* | *-0.03* | *1.20* | *-0.16* | *1.46* | *0.97* | *171.97* | *0.66* | *0.10* |

| ***Network*** | ***A*** | ***B*** | ***A*** | | ***B*** | | ***T*** | ***dof*** | $P_{FDR}$ | ***Hedges’ g*** |
|---|---|---|---|---|---|---|---|---|---|---|
| | | | ***mean*** | ***std*** | ***mean*** | ***std*** | | | | |
| ***Frontoparietal*** | *MDD* | *SSD* | *-0.03* | *1.20* | *-0.04* | *1.29* | *0.10* | *175.88* | *0.92* | *0.01* |
| ***Frontoparietal*** | *ANX+MDD* | *BD* | *-0.10* | *1.27* | *-0.16* | *1.46* | *0.37* | *255.44* | *0.79* | *0.04* |
| ***Frontoparietal*** | *ANX+MDD* | *SSD* | *-0.10* | *1.27* | *-0.04* | *1.29* | *-0.44* | *272.16* | *0.79* | *-0.05* |
| ***Frontoparietal*** | *BD* | *SSD* | *-0.16* | *1.46* | *-0.04* | *1.29* | *-0.70* | *265.68* | *0.69* | *-0.09* |
| ***Default*** | *Non-clinical* | *MDD* | *0.01* | *1.19* | *-0.06* | *1.19* | *1.08* | *1576.56* | *0.35* | *0.05* |
| ***Default*** | *Non-clinical* | *ANX+MDD* | *0.01* | *1.19* | *0.01* | *1.29* | *-0.01* | *332.08* | *1.00* | *-0.00* |
| ***Default*** | *Non-clinical* | *BD* | *0.01* | *1.19* | *-0.21* | *1.18* | *2.00* | *179.43* | *0.09* | *0.18* |
| ***Default*** | *Non-clinical* | *SSD* | *0.01* | *1.19* | *0.48* | *1.43* | *-3.67* | *159.36* | *0.00* | *-0.39* |
| ***Default*** | *MDD* | *ANX+MDD* | *-0.06* | *1.19* | *0.01* | *1.29* | *-0.67* | *359.11* | *0.56* | *-0.05* |
| ***Default*** | *MDD* | *BD* | *-0.06* | *1.19* | *-0.21* | *1.18* | *1.39* | *191.29* | *0.24* | *0.13* |
| ***Default*** | *MDD* | *SSD* | *-0.06* | *1.19* | *0.48* | *1.43* | *-4.11* | *166.77* | $< .001$ | *-0.44* |
| ***Default*** | *ANX+MDD* | *BD* | *0.01* | *1.29* | *-0.21* | *1.18* | *1.64* | *306.69* | *0.17* | *0.17* |
| ***Default*** | *ANX+MDD* | *SSD* | *0.01* | *1.29* | *0.48* | *1.43* | *-3.17* | *253.51* | *0.00* | *-0.35* |
| ***Default*** | *BD* | *SSD* | *-0.21* | *1.18* | *0.48* | *1.43* | *-4.34* | *255.75* | $< .001$ | *-0.53* |

*Note.* Vis = visual network, SomMot = somatomotor network, DorsAttn = dorsal attention network, VentAttn = ventral attention network, Limbic = limbic network, Frontoparietal = frontoparietal network, Default = default mode network; MDD = major depressive disorder; BD = bipolar disorder; ANX+MDD = anxiety + major depressive disorder; SSD = schizophrenia spectrum disorder; dof = degrees of freedom, FDR = false discovery rate.

**eTable 8.** *Associations of Medication Status with* Network Deviation Scores in the Clinical Sample

| Network | β (95% CI) | Hedges‘ g | $P_{FDR}$ |
| --- | --- | --- | --- |
| Visual | -0.06 (-0.18 to 0.05) | -0.06 | 0.66 |
| Somatomotor | -0.20 (-0.30 to -0.10) | -0.24 | < .001 |
| Dorsal attention | -0.02 (-0.16 to 0.13) | -0.01 | 0.83 |
| Ventral attention | -0.03 (-0.16 to 0.10) | -0.03 | 0.83 |
| Limbic | 0.10 (-0.03 to 0.23) | 0.09 | 0.45 |
| Frontoparietal | 0.02 (-0.13 to 0.17) | 0.01 | 0.83 |
| Default | -0.03 (-0.18 to 0.12) | -0.03 | 0.83 |

### eFigures

**eFigure 1.** *Sample Selection for the Reference Cohort*

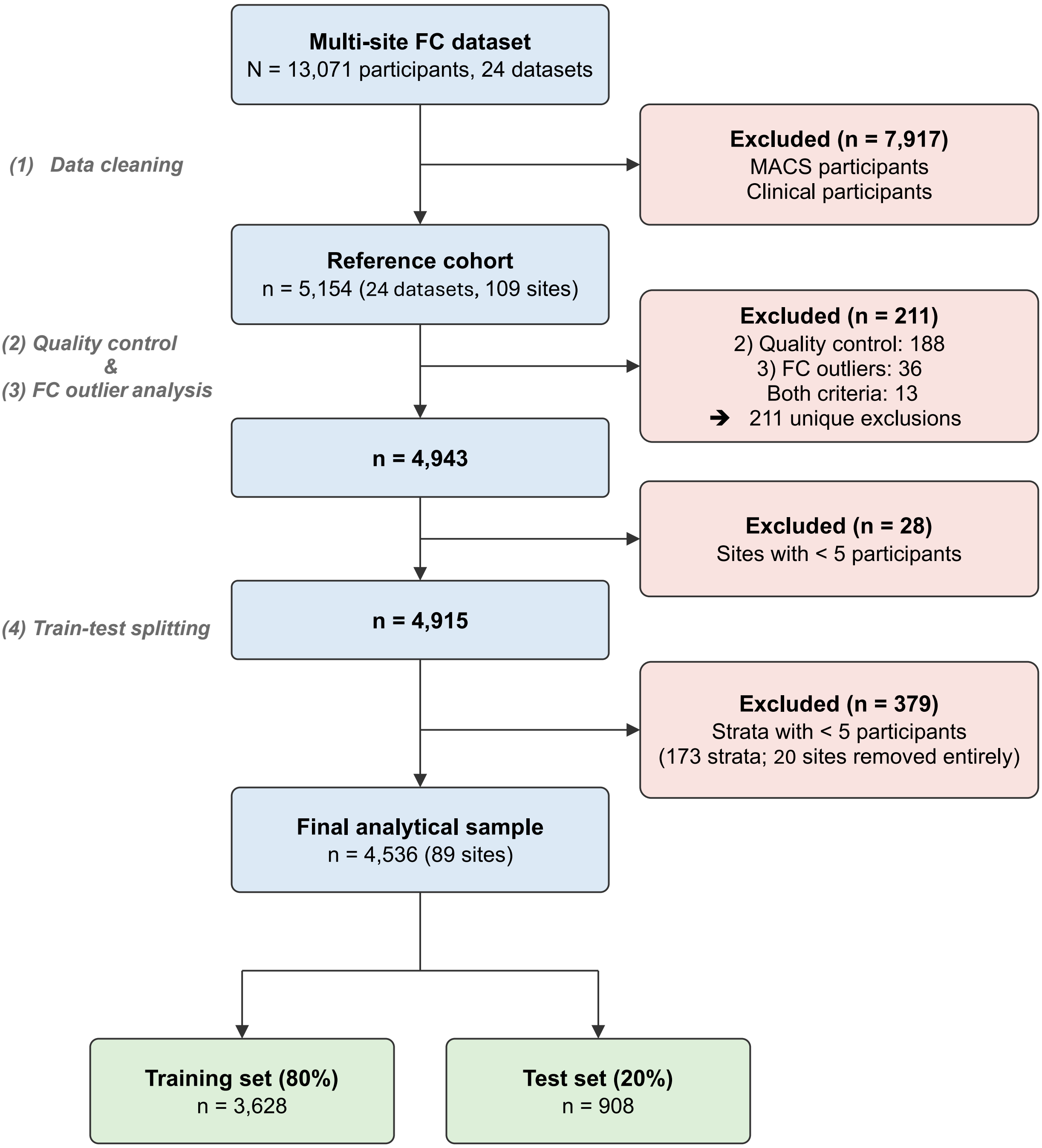



*Note.* Of 13,071 participants from 24 datasets, MACS participants and individuals with a clinical diagnosis were removed (n(removed) = 7,917; n(remaining) = 5,154). Quality control and functional connectivity (FC) outlier analysis were applied in parallel within each site (211 exclusions; 13 participants met both criteria; n(remaining) = 4,943). Sites with fewer than 5 participants (28 participants) and age quintile × sex × site strata with fewer than 5 participants (379 participants) were removed. The remaining 4,536 participants from 89 sites were split into training (n = 3,628) and test (n= 908) sets.

**eFigure 2.** *Sample Selection for the MACS Cohort*

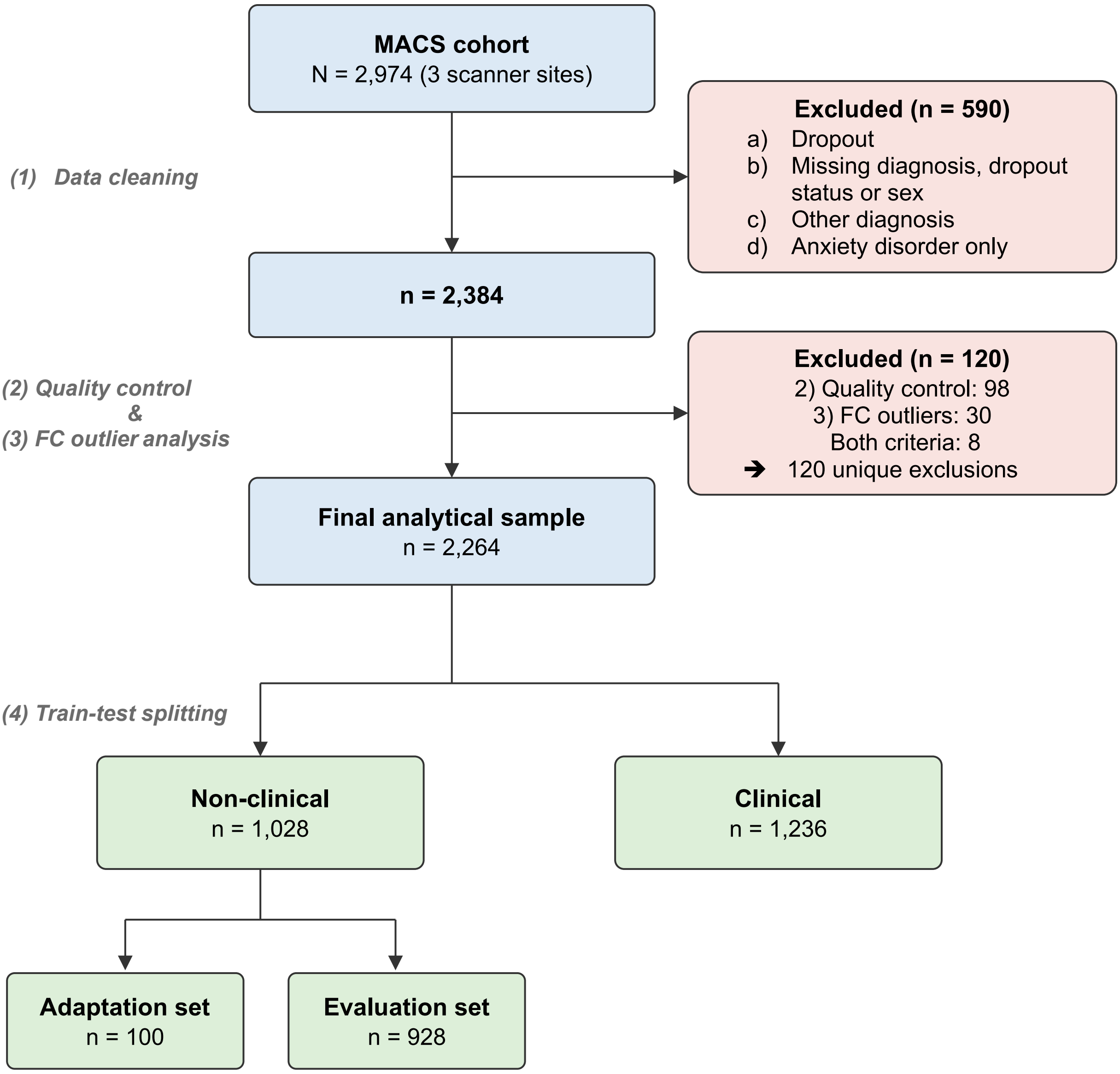



*Note.* Of 2,974 participants from 3 scanner sites, 590 were excluded during data cleaning (dropout; missing diagnosis, dropout status, or sex; other diagnosis; anxiety disorder only). Quality control and FC outlier analysis excluded a further 120 participants (8 met both criteria). The final sample (n = 2,264) comprised 1,028 non-clinical individuals (adaptation, n = 100; evaluation, n = 928) and 1,236 clinical individuals.

**eFigure 3.** *Age and Sex Distribution of Reference and MACS Samples*

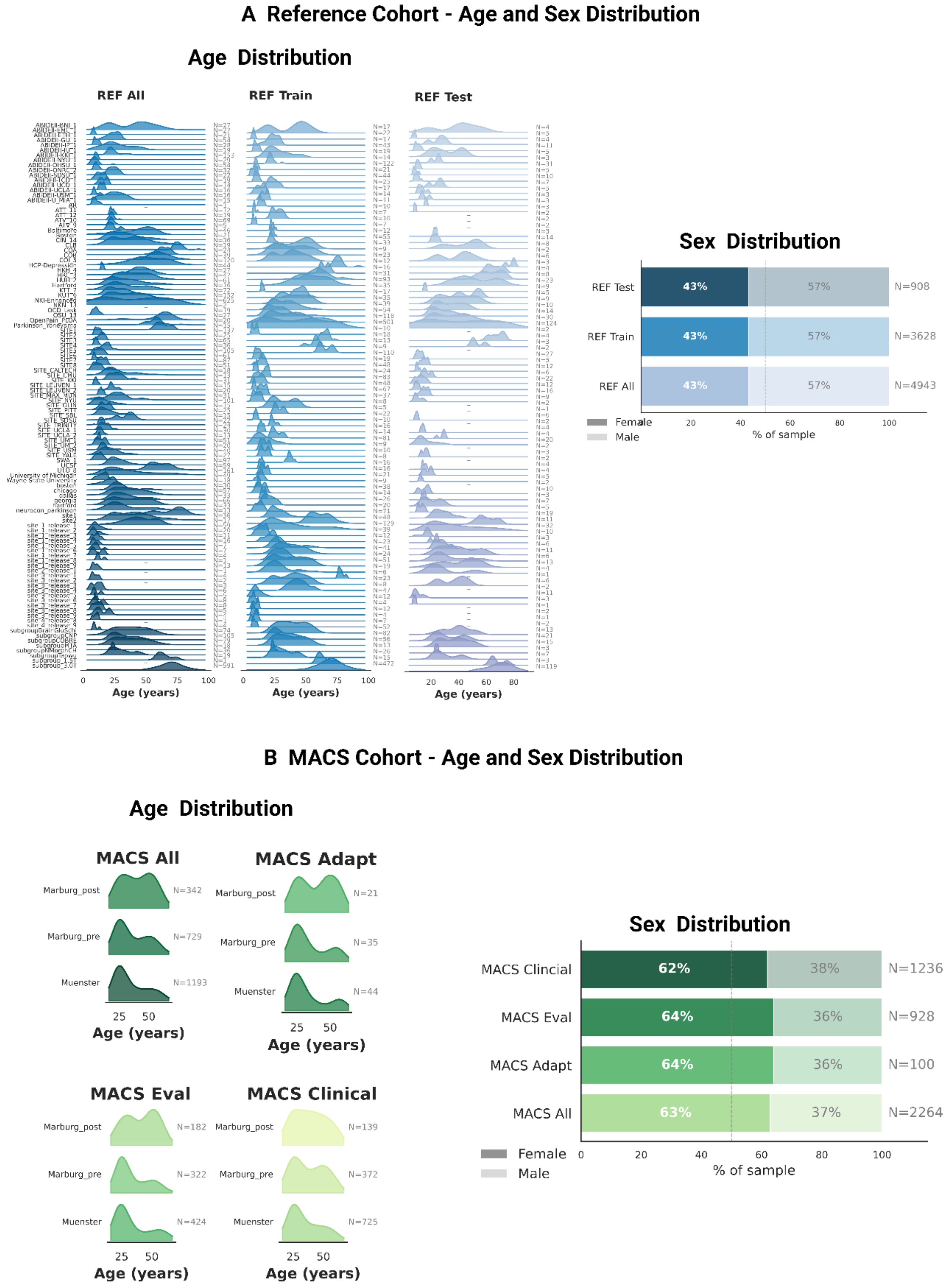



*Note.* A, Age per site in the normative sample (all, training, test) and proportions of female and male participants per sample. Here, the sample size of REF ALL refers to the sample before data splitting. Curves are kernel density estimates; numbers indicate participants per site. B, Age distribution per MACS scanner site (all, adaptation, evaluation, clinical; Marburg_pre and Marburg_post denote data acquired before and after hardware change) and proportions of female and male participants per sample.

**eFigure 4.** *Distribution of Deviation Scores in the Reference Cohort*

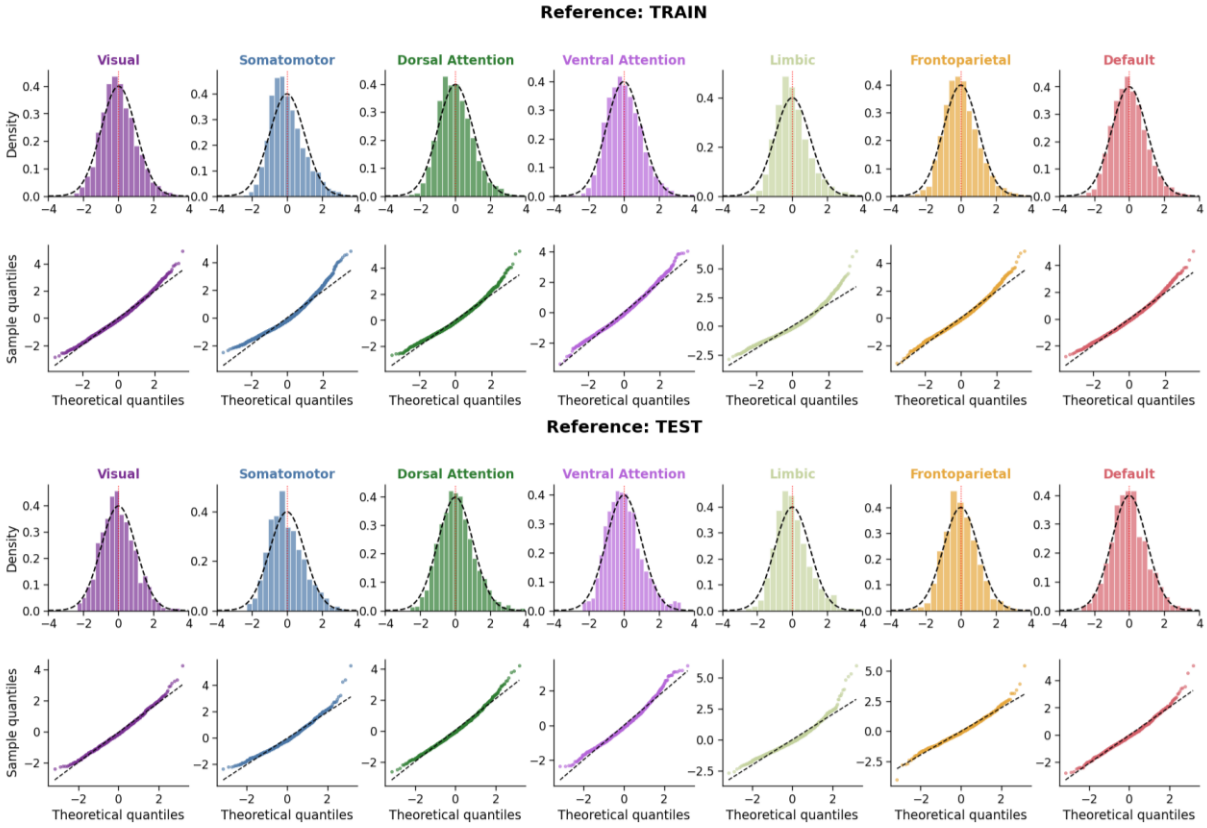



*Note.* Histograms and quantile-quantile (Q-Q) plots of deviation scores (z) for the seven Yeo networks in the training (top) and test (bottom) sets. Dashed lines indicate the standard normal density (histograms) and the reference line (Q-Q plots). Dotted vertical lines mark $z = 0$; Vis = visual network, SomMot = somatomotor network, DorsAttn = dorsal attention network, SalVentAttn = ventral attention network, Limbic = limbic network, Frontoparietal = frontoparietal network, Default = default mode network;

**eFigure 5.** *Distribution of Deviation Scores in the MACS Cohort*

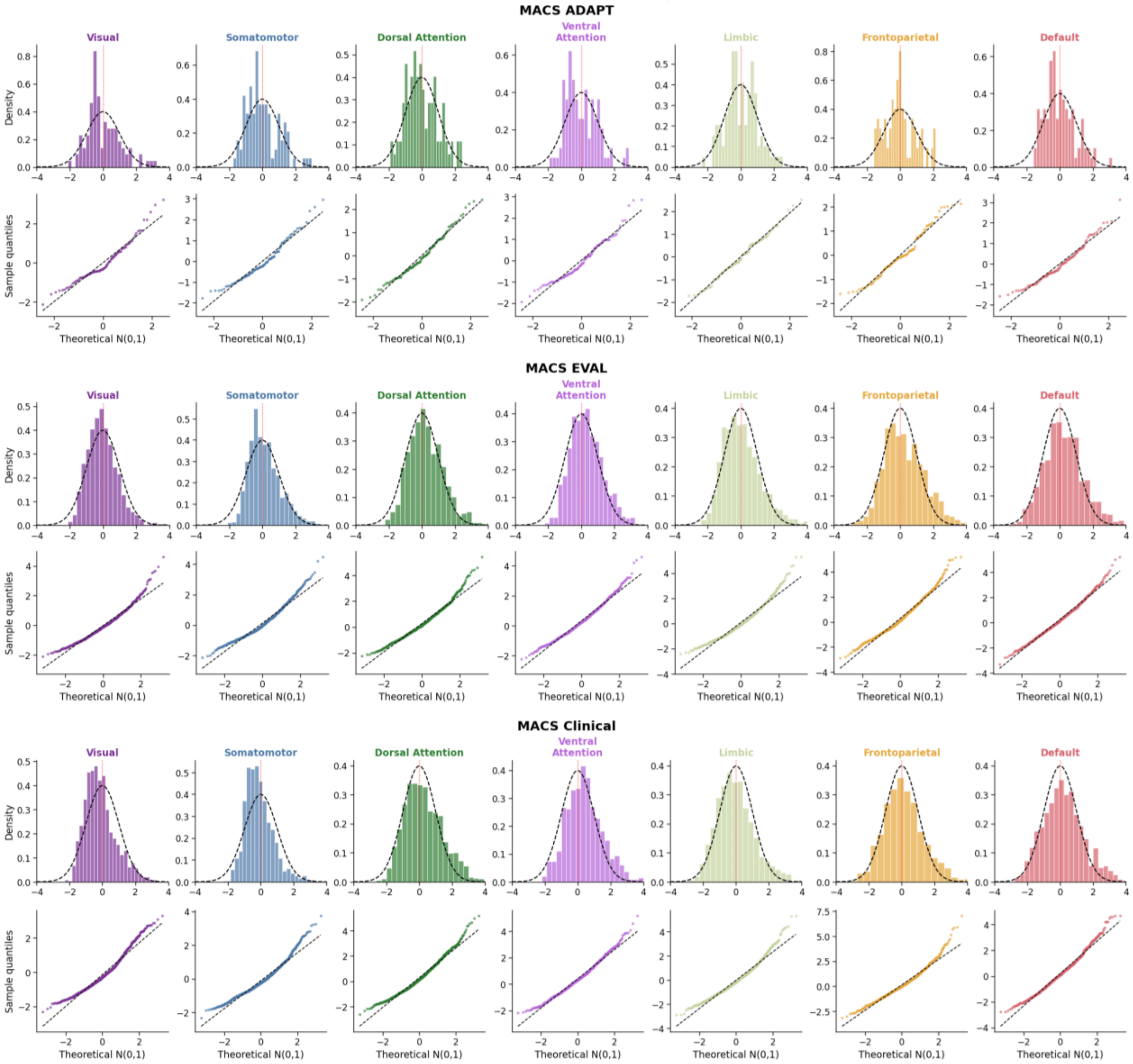


*Note.* Histograms and Q-Q plots of deviation scores for the seven Yeo networks in the adaptation (top), evaluation (middle), and clinical (bottom) samples. Dashed lines indicate the standard normal density (histograms) and the reference line (Q-Q plots). Dotted vertical lines mark $z = 0$.

**eFigure 6.** *Contingency Table of Extreme Deviations by Diagnostic Group*

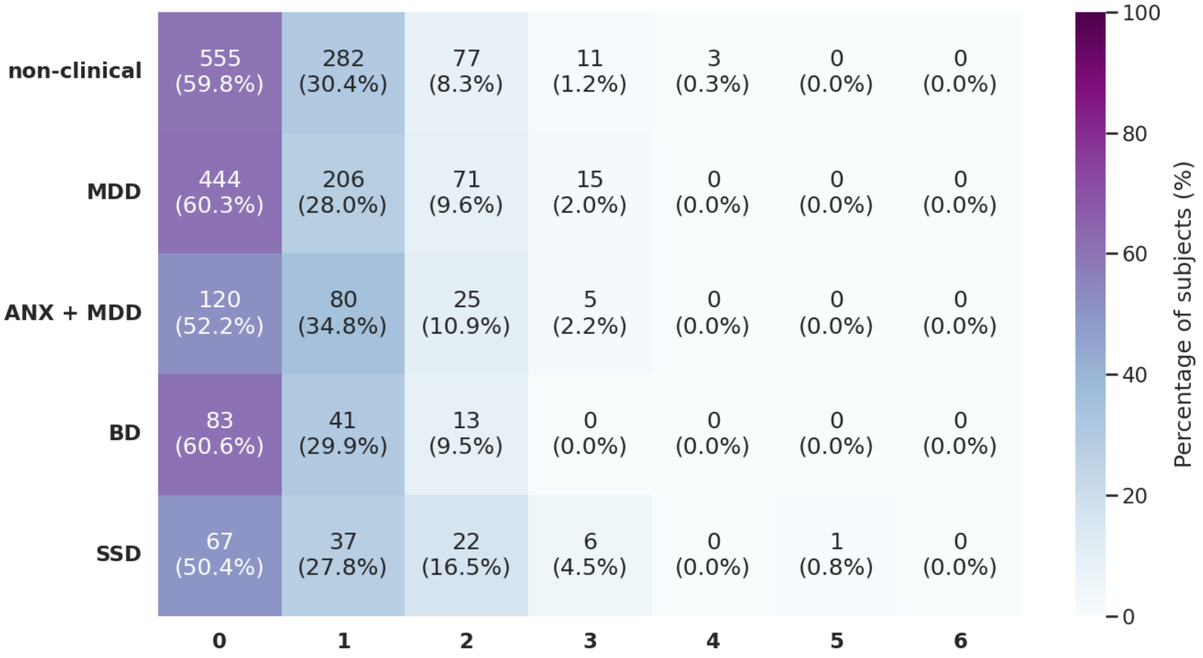

| | 0 | 1 | 2 | 3 | 4 | 5 | 6 |
|---|---|---|---|---|---|---|---|
| **non-clinical** | 555 (59.8%) | 282 (30.4%) | 77 (8.3%) | 11 (1.2%) | 3 (0.3%) | 0 (0.0%) | 0 (0.0%) |
| **MDD** | 444 (60.3%) | 206 (28.0%) | 71 (9.6%) | 15 (2.0%) | 0 (0.0%) | 0 (0.0%) | 0 (0.0%) |
| **ANX + MDD** | 120 (52.2%) | 80 (34.8%) | 25 (10.9%) | 5 (2.2%) | 0 (0.0%) | 0 (0.0%) | 0 (0.0%) |
| **BD** | 83 (60.6%) | 41 (29.9%) | 13 (9.5%) | 0 (0.0%) | 0 (0.0%) | 0 (0.0%) | 0 (0.0%) |
| **SSD** | 67 (50.4%) | 37 (27.8%) | 22 (16.5%) | 6 (4.5%) | 0 (0.0%) | 1 (0.8%) | 0 (0.0%) |



*Note.* Number of individuals in each diagnostic group with 0 to 6 networks showing an extreme deviation ($|z| > 1.96$). No individual showed extreme deviations in all seven networks. Color indicates the percentage.

**eFigure 7.** *Deviation Profiles of Non-Clinical and Clinical Groups*

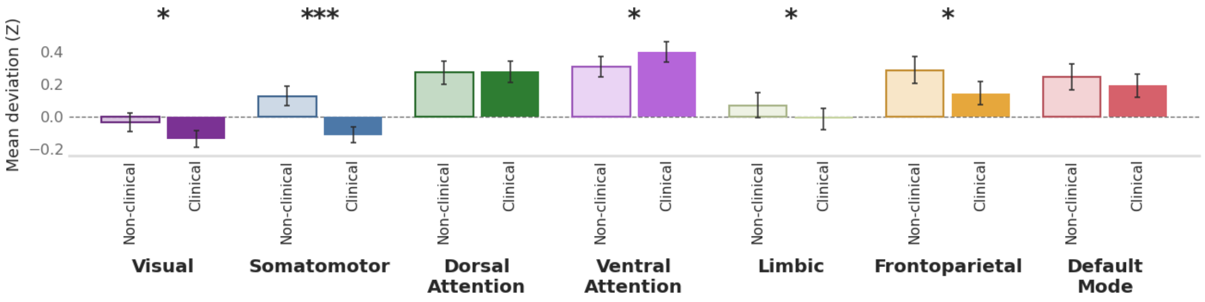



*Note.* Non-clinical (n = 928) vs clinical (n = 1,236) individuals including MDD (n = 736), ANX + MDD (n = 230), BD (n = 137), and SSD (n = 133). Bars show unadjusted mean deviation scores; error bars, 95% CIs. Outlined light bars indicate the non-clinical group; the dashed line, zero deviation. Asterisks mark ANCOVA group effects, false discovery rate (FDR) corrected across the seven networks (*$p_{FDR} < .05$; ** $p_{FDR} < .01$; *** $p_{FDR} < .001$). MDD = major depressive disorder; ANX + MDD = anxiety disorder with comorbid MDD; BD = bipolar disorder; SSD = schizophrenia spectrum disorder.

**eFigure 8.** *Association between Network Deviations x SCL-90-R Symptoms*

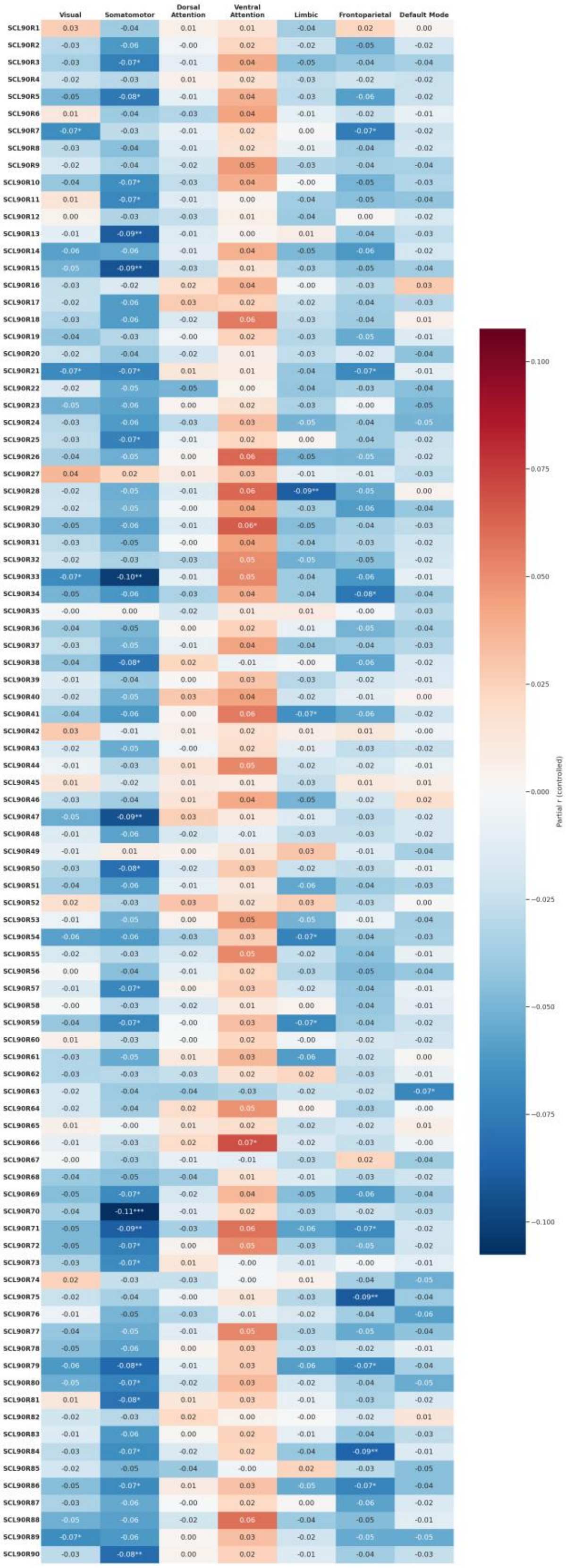

| | Visual | Somatomotor | Dorsal Attention | Ventral Attention | Limbic | Frontoparietal | Default Mode |
|---|---|---|---|---|---|---|---|
| SCL90R1 | 0.03 | -0.04 | 0.01 | 0.01 | -0.04 | 0.02 | 0.00 |
| SCL90R2 | -0.03 | -0.06 | -0.00 | 0.02 | -0.02 | -0.05 | -0.02 |
| SCL90R3 | -0.03 | -0.07* | -0.01 | 0.04 | -0.05 | -0.04 | -0.04 |
| SCL90R4 | -0.02 | -0.03 | 0.01 | 0.02 | -0.03 | -0.02 | -0.02 |
| SCL90R5 | -0.05 | -0.08* | -0.01 | 0.04 | -0.03 | -0.06 | -0.02 |
| SCL90R6 | 0.01 | -0.04 | -0.03 | 0.04 | -0.01 | -0.02 | -0.01 |
| SCL90R7 | -0.07* | -0.03 | -0.01 | 0.02 | 0.00 | -0.07* | -0.02 |
| SCL90R8 | -0.03 | -0.04 | -0.01 | 0.02 | -0.01 | -0.04 | -0.02 |
| SCL90R9 | -0.02 | -0.04 | -0.02 | 0.05 | -0.03 | -0.04 | -0.04 |
| SCL90R10 | -0.04 | -0.07* | -0.03 | 0.04 | -0.00 | -0.05 | -0.03 |
| SCL90R11 | 0.01 | -0.07* | -0.01 | 0.00 | -0.04 | -0.05 | -0.04 |
| SCL90R12 | 0.00 | -0.03 | -0.03 | 0.01 | -0.04 | 0.00 | -0.02 |
| SCL90R13 | -0.01 | -0.09** | -0.01 | 0.00 | 0.01 | -0.04 | -0.03 |
| SCL90R14 | -0.06 | -0.06 | -0.01 | 0.04 | -0.05 | -0.06 | -0.02 |
| SCL90R15 | -0.05 | -0.09** | -0.03 | 0.01 | -0.03 | -0.05 | -0.04 |
| SCL90R16 | -0.03 | -0.02 | 0.02 | 0.04 | -0.00 | -0.03 | 0.03 |
| SCL90R17 | -0.02 | -0.06 | 0.03 | 0.02 | -0.02 | -0.04 | -0.03 |
| SCL90R18 | -0.03 | -0.06 | -0.02 | 0.06 | -0.03 | -0.04 | 0.01 |
| SCL90R19 | -0.04 | -0.03 | -0.00 | 0.02 | -0.03 | -0.05 | -0.01 |
| SCL90R20 | -0.02 | -0.04 | -0.02 | 0.01 | -0.03 | -0.02 | -0.04 |
| SCL90R21 | -0.07* | -0.07* | 0.01 | 0.01 | -0.04 | -0.07* | -0.01 |
| SCL90R22 | -0.02 | -0.05 | -0.05 | 0.00 | -0.04 | -0.03 | -0.04 |
| SCL90R23 | -0.05 | -0.06 | 0.00 | 0.02 | -0.03 | -0.00 | -0.05 |
| SCL90R24 | -0.03 | -0.06 | -0.03 | 0.03 | -0.05 | -0.04 | -0.05 |
| SCL90R25 | -0.03 | -0.07* | -0.01 | 0.02 | 0.00 | -0.04 | -0.02 |
| SCL90R26 | -0.04 | -0.05 | 0.00 | 0.06 | -0.05 | -0.05 | -0.02 |
| SCL90R27 | 0.04 | 0.02 | 0.01 | 0.03 | -0.01 | -0.01 | -0.03 |
| SCL90R28 | -0.02 | -0.05 | -0.01 | 0.06 | -0.09** | -0.05 | 0.00 |
| SCL90R29 | -0.02 | -0.05 | -0.00 | 0.04 | -0.03 | -0.06 | -0.04 |
| SCL90R30 | -0.05 | -0.06 | -0.01 | 0.06* | -0.05 | -0.04 | -0.03 |
| SCL90R31 | -0.03 | -0.05 | -0.00 | 0.04 | -0.04 | -0.03 | -0.02 |
| SCL90R32 | -0.02 | -0.03 | -0.03 | 0.05 | -0.05 | -0.05 | -0.02 |
| SCL90R33 | -0.07* | -0.10** | -0.01 | 0.05 | -0.04 | -0.06 | -0.01 |
| SCL90R34 | -0.05 | -0.06 | -0.03 | 0.04 | -0.04 | -0.08* | -0.04 |
| SCL90R35 | -0.00 | 0.00 | -0.02 | 0.01 | 0.01 | -0.00 | -0.03 |
| SCL90R36 | -0.04 | -0.05 | 0.00 | 0.02 | -0.01 | -0.05 | -0.04 |
| SCL90R37 | -0.03 | -0.05 | -0.01 | 0.04 | -0.04 | -0.04 | -0.03 |
| SCL90R38 | -0.04 | -0.08* | 0.02 | -0.01 | -0.00 | -0.06 | -0.02 |
| SCL90R39 | -0.01 | -0.04 | 0.00 | 0.03 | -0.03 | -0.02 | -0.01 |
| SCL90R40 | -0.02 | -0.05 | 0.03 | 0.04 | -0.02 | -0.01 | 0.00 |
| SCL90R41 | -0.04 | -0.06 | 0.00 | 0.06 | -0.07* | -0.06 | -0.02 |
| SCL90R42 | 0.03 | -0.01 | 0.01 | 0.02 | 0.01 | 0.01 | -0.00 |
| SCL90R43 | -0.02 | -0.05 | -0.00 | 0.02 | -0.01 | -0.03 | -0.02 |
| SCL90R44 | -0.01 | -0.03 | 0.01 | 0.05 | -0.02 | -0.02 | -0.01 |
| SCL90R45 | 0.01 | -0.02 | 0.01 | 0.01 | -0.03 | 0.01 | 0.01 |
| SCL90R46 | -0.03 | -0.04 | 0.01 | 0.04 | -0.05 | -0.02 | 0.02 |
| SCL90R47 | -0.05 | -0.09** | 0.03 | 0.01 | -0.01 | -0.03 | -0.02 |
| SCL90R48 | -0.01 | -0.06 | -0.02 | -0.01 | -0.03 | -0.03 | -0.02 |
| SCL90R49 | -0.01 | 0.01 | 0.00 | 0.01 | 0.03 | -0.01 | -0.04 |
| SCL90R50 | -0.03 | -0.08* | -0.02 | 0.03 | -0.02 | -0.03 | -0.01 |
| SCL90R51 | -0.04 | -0.06 | -0.01 | 0.01 | -0.06 | -0.04 | -0.03 |
| SCL90R52 | 0.02 | -0.03 | 0.03 | 0.02 | 0.03 | -0.03 | 0.00 |
| SCL90R53 | -0.01 | -0.05 | 0.00 | 0.05 | -0.05 | -0.01 | -0.04 |
| SCL90R54 | -0.06 | -0.06 | -0.03 | 0.03 | -0.07* | -0.04 | -0.03 |
| SCL90R55 | -0.02 | -0.03 | -0.02 | 0.05 | -0.02 | -0.04 | -0.01 |
| SCL90R56 | 0.00 | -0.04 | -0.01 | 0.02 | -0.03 | -0.05 | -0.04 |
| SCL90R57 | -0.01 | -0.07* | 0.00 | 0.03 | -0.02 | -0.04 | -0.01 |
| SCL90R58 | -0.00 | -0.03 | -0.02 | 0.01 | 0.00 | -0.04 | -0.01 |
| SCL90R59 | -0.04 | -0.07* | -0.00 | 0.03 | -0.07* | -0.04 | -0.02 |
| SCL90R60 | 0.01 | -0.03 | -0.00 | 0.02 | -0.00 | -0.02 | -0.02 |
| SCL90R61 | -0.03 | -0.05 | 0.01 | 0.03 | -0.06 | -0.02 | 0.00 |
| SCL90R62 | -0.03 | -0.03 | -0.03 | 0.02 | 0.02 | -0.03 | -0.01 |
| SCL90R63 | -0.02 | -0.04 | -0.04 | -0.03 | -0.02 | -0.02 | -0.07* |
| SCL90R64 | -0.02 | -0.04 | 0.02 | 0.05 | 0.00 | -0.03 | -0.00 |
| SCL90R65 | 0.01 | -0.00 | 0.01 | 0.02 | -0.02 | -0.02 | 0.01 |
| SCL90R66 | -0.01 | -0.03 | 0.02 | 0.07* | -0.02 | -0.03 | -0.00 |
| SCL90R67 | -0.00 | -0.03 | -0.01 | -0.01 | -0.03 | 0.02 | -0.04 |
| SCL90R68 | -0.04 | -0.05 | -0.04 | 0.01 | -0.01 | -0.03 | -0.02 |
| SCL90R69 | -0.05 | -0.07* | -0.02 | 0.04 | -0.05 | -0.06 | -0.04 |
| SCL90R70 | -0.04 | -0.11*** | -0.01 | 0.02 | -0.03 | -0.02 | -0.03 |
| SCL90R71 | -0.05 | -0.09** | -0.03 | 0.06 | -0.06 | -0.07* | -0.02 |
| SCL90R72 | -0.05 | -0.07* | 0.00 | 0.05 | -0.03 | -0.05 | -0.02 |
| SCL90R73 | -0.03 | -0.07* | 0.01 | -0.00 | -0.01 | -0.00 | -0.01 |
| SCL90R74 | 0.02 | -0.03 | -0.03 | -0.00 | 0.01 | -0.04 | -0.05 |
| SCL90R75 | -0.02 | -0.04 | -0.00 | 0.01 | -0.03 | -0.09** | -0.04 |
| SCL90R76 | -0.01 | -0.05 | -0.03 | -0.01 | -0.02 | -0.04 | -0.06 |
| SCL90R77 | -0.04 | -0.05 | -0.01 | 0.05 | -0.03 | -0.05 | -0.04 |
| SCL90R78 | -0.05 | -0.06 | 0.00 | 0.03 | -0.03 | -0.02 | -0.01 |
| SCL90R79 | -0.06 | -0.08** | -0.01 | 0.03 | -0.06 | -0.07* | -0.04 |
| SCL90R80 | -0.05 | -0.07* | -0.02 | 0.03 | -0.02 | -0.04 | -0.05 |
| SCL90R81 | 0.01 | -0.08* | 0.01 | 0.03 | -0.01 | -0.03 | -0.02 |
| SCL90R82 | -0.02 | -0.03 | 0.02 | 0.00 | -0.00 | -0.02 | 0.01 |
| SCL90R83 | -0.01 | -0.06 | 0.00 | 0.02 | -0.01 | -0.04 | -0.03 |
| SCL90R84 | -0.03 | -0.07* | -0.02 | 0.02 | -0.04 | -0.09** | -0.01 |
| SCL90R85 | -0.02 | -0.05 | -0.04 | -0.00 | 0.02 | -0.03 | -0.05 |
| SCL90R86 | -0.05 | -0.07* | 0.01 | 0.03 | -0.05 | -0.07* | -0.04 |
| SCL90R87 | -0.03 | -0.06 | -0.00 | 0.02 | 0.00 | -0.06 | -0.02 |
| SCL90R88 | -0.05 | -0.06 | -0.02 | 0.06 | -0.04 | -0.05 | -0.01 |
| SCL90R89 | -0.07* | -0.06 | 0.00 | 0.03 | -0.02 | -0.05 | -0.05 |
| SCL90R90 | -0.03 | -0.08** | 0.00 | 0.02 | -0.01 | -0.04 | -0.03 |



*Note.* Spearman partial correlations between deviation scores of the seven networks and the 90 SCL-90-R symptom items, adjusted for age, sex, site, framewise displacement (FD), DVARS, and number of scrubbed volumes. Asterisks indicate FDR-corrected P-values across all network-item pairs (*$p_{FDR}$ < .05; ** $p_{FDR}$ < .01; *** $p_{FDR}$ < .001).

**eFigure 9.** *Diagnostic Group Differences in Raw Within-network FC*

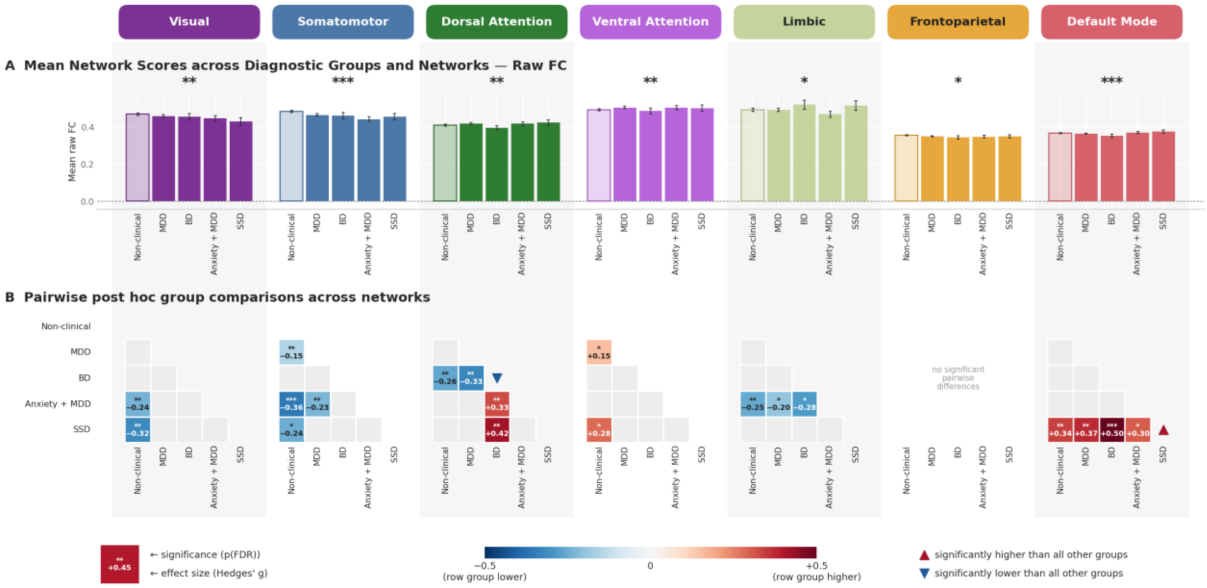



*Note.* A, Mean raw FC per diagnostic group (Non-clinical (n = 928), MDD (n = 736), Anxiety + MDD (n = 230), BD (n = 137), SSD (n = 133)); error bars indicate 95% CIs of the group mean (unadjusted). Asterisks mark ANCOVA diagnostic group effects, FDR corrected across networks (*$p_{FDR} < .05$; ** $p_{FDR} < .01$; *** $p_{FDR} < .001$). B, Pairwise post hoc comparisons. Colored cells show Hedges’ g of significant differences (row minus column group); red indicates higher and blue lower values in the row group. Triangles mark groups significantly higher or lower than all other groups.

**eFigure 10.** *Association Between Raw Within-network FC and SCL-90-Syndromes*

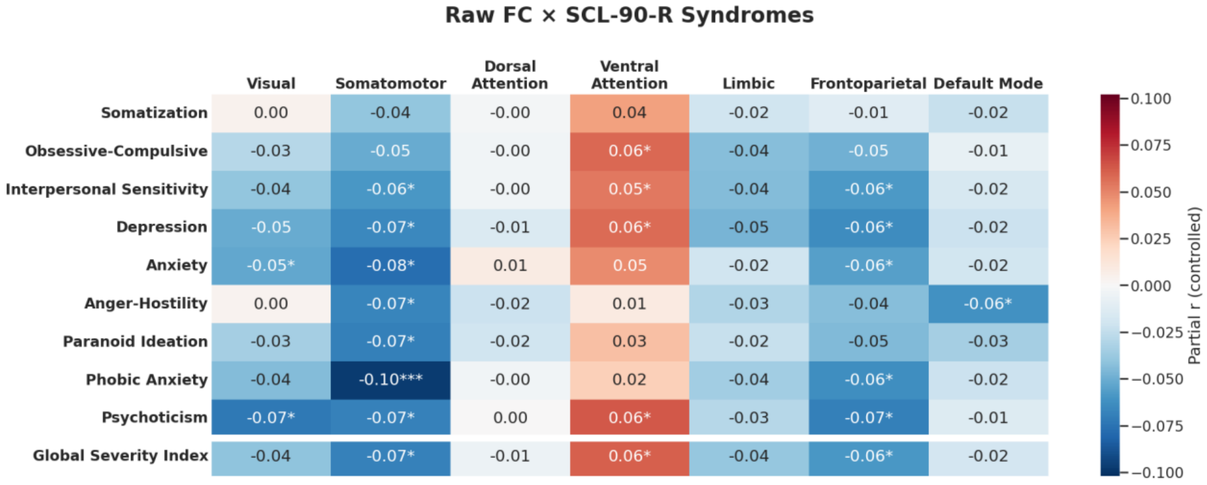

**Raw FC × SCL-90-R Syndromes**

| | Visual | Somatomotor | Dorsal Attention | Ventral Attention | Limbic | Frontoparietal | Default Mode |
|---|---|---|---|---|---|---|---|
| Somatization | 0.00 | -0.04 | -0.00 | 0.04 | -0.02 | -0.01 | -0.02 |
| Obsessive-Compulsive | -0.03 | -0.05 | -0.00 | 0.06* | -0.04 | -0.05 | -0.01 |
| Interpersonal Sensitivity | -0.04 | -0.06* | -0.00 | 0.05* | -0.04 | -0.06* | -0.02 |
| Depression | -0.05 | -0.07* | -0.01 | 0.06* | -0.05 | -0.06* | -0.02 |
| Anxiety | -0.05* | -0.08* | 0.01 | 0.05 | -0.02 | -0.06* | -0.02 |
| Anger-Hostility | 0.00 | -0.07* | -0.02 | 0.01 | -0.03 | -0.04 | -0.06* |
| Paranoid Ideation | -0.03 | -0.07* | -0.02 | 0.03 | -0.02 | -0.05 | -0.03 |
| Phobic Anxiety | -0.04 | -0.10*** | -0.00 | 0.02 | -0.04 | -0.06* | -0.02 |
| Psychoticism | -0.07* | -0.07* | 0.00 | 0.06* | -0.03 | -0.07* | -0.01 |
| Global Severity Index | -0.04 | -0.07* | -0.01 | 0.06* | -0.04 | -0.06* | -0.02 |



*Note.* Heatmap of Spearman partial correlation coefficients between raw within-network FC scores in each of the seven Yeo networks and SCL-90-R syndrome scales and the global severity index, controlling for age, sex, site, FD, DVARS, and number of scrubbed volumes; reported p-values are globally FDR-corrected (*$p_{FDR} < .05$; ** $p_{FDR} < .01$; *** $p_{FDR} < .001$).

**eFigure 11.** *Association between Raw Within-Network FC Scores x SCL-90-R Symptoms*

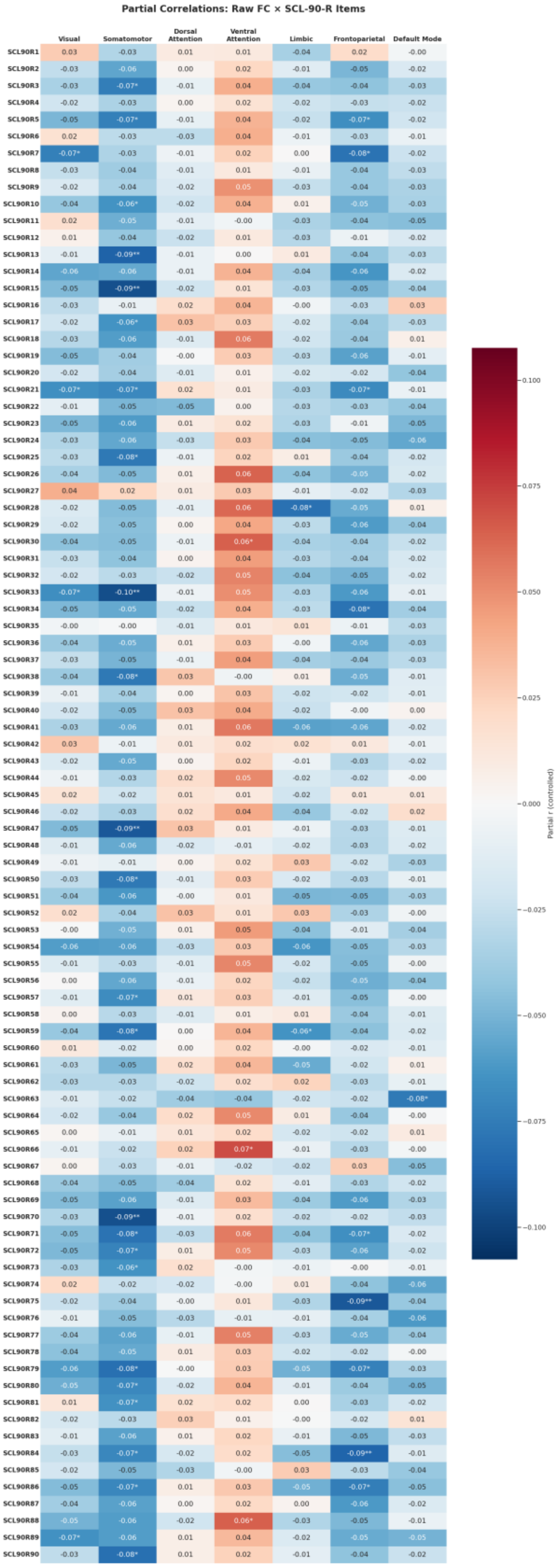

**Partial Correlations: Raw FC × SCL-90-R Items**

| | Visual | Somatomotor | Dorsal Attention | Ventral Attention | Limbic | Frontoparietal | Default Mode |
|---|---|---|---|---|---|---|---|
| SCL90R1 | 0.03 | -0.03 | 0.01 | 0.01 | -0.04 | 0.02 | -0.00 |
| SCL90R2 | -0.03 | -0.06 | 0.00 | 0.02 | -0.01 | -0.05 | -0.02 |
| SCL90R3 | -0.03 | -0.07* | -0.01 | 0.04 | -0.04 | -0.04 | -0.03 |
| SCL90R4 | -0.02 | -0.03 | 0.00 | 0.02 | -0.02 | -0.03 | -0.02 |
| SCL90R5 | -0.05 | -0.07* | -0.01 | 0.04 | -0.02 | -0.07* | -0.02 |
| SCL90R6 | 0.02 | -0.03 | -0.03 | 0.04 | -0.01 | -0.03 | -0.01 |
| SCL90R7 | -0.07* | -0.03 | -0.01 | 0.02 | 0.00 | -0.08* | -0.02 |
| SCL90R8 | -0.03 | -0.04 | -0.01 | 0.01 | -0.01 | -0.04 | -0.03 |
| SCL90R9 | -0.02 | -0.04 | -0.02 | 0.05 | -0.03 | -0.04 | -0.03 |
| SCL90R10 | -0.04 | -0.06* | -0.02 | 0.04 | 0.01 | -0.05 | -0.03 |
| SCL90R11 | 0.02 | -0.05 | -0.01 | -0.00 | -0.03 | -0.04 | -0.05 |
| SCL90R12 | 0.01 | -0.04 | -0.02 | 0.01 | -0.03 | -0.01 | -0.02 |
| SCL90R13 | -0.01 | -0.09** | -0.01 | 0.00 | 0.01 | -0.04 | -0.03 |
| SCL90R14 | -0.06 | -0.06 | -0.01 | 0.04 | -0.04 | -0.06 | -0.02 |
| SCL90R15 | -0.05 | -0.09** | -0.02 | 0.01 | -0.03 | -0.05 | -0.04 |
| SCL90R16 | -0.03 | -0.01 | 0.02 | 0.04 | -0.00 | -0.03 | 0.03 |
| SCL90R17 | -0.02 | -0.06* | 0.03 | 0.03 | -0.02 | -0.04 | -0.03 |
| SCL90R18 | -0.03 | -0.06 | -0.01 | 0.06 | -0.02 | -0.04 | 0.01 |
| SCL90R19 | -0.05 | -0.04 | -0.00 | 0.03 | -0.03 | -0.06 | -0.01 |
| SCL90R20 | -0.02 | -0.04 | -0.01 | 0.01 | -0.02 | -0.02 | -0.04 |
| SCL90R21 | -0.07* | -0.07* | 0.02 | 0.01 | -0.03 | -0.07* | -0.01 |
| SCL90R22 | -0.01 | -0.05 | -0.05 | 0.00 | -0.03 | -0.03 | -0.04 |
| SCL90R23 | -0.05 | -0.06 | 0.01 | 0.02 | -0.03 | -0.01 | -0.05 |
| SCL90R24 | -0.03 | -0.06 | -0.03 | 0.03 | -0.04 | -0.05 | -0.06 |
| SCL90R25 | -0.03 | -0.08* | -0.01 | 0.02 | 0.01 | -0.04 | -0.02 |
| SCL90R26 | -0.04 | -0.05 | 0.01 | 0.06 | -0.04 | -0.05 | -0.02 |
| SCL90R27 | 0.04 | 0.02 | 0.01 | 0.03 | -0.01 | -0.02 | -0.03 |
| SCL90R28 | -0.02 | -0.05 | -0.01 | 0.06 | -0.08* | -0.05 | 0.01 |
| SCL90R29 | -0.02 | -0.05 | 0.00 | 0.04 | -0.03 | -0.06 | -0.04 |
| SCL90R30 | -0.04 | -0.05 | -0.01 | 0.06* | -0.04 | -0.04 | -0.02 |
| SCL90R31 | -0.03 | -0.04 | 0.00 | 0.04 | -0.03 | -0.04 | -0.02 |
| SCL90R32 | -0.02 | -0.03 | -0.02 | 0.05 | -0.04 | -0.05 | -0.02 |
| SCL90R33 | -0.07* | -0.10** | -0.01 | 0.05 | -0.03 | -0.06 | -0.01 |
| SCL90R34 | -0.05 | -0.05 | -0.02 | 0.04 | -0.03 | -0.08* | -0.04 |
| SCL90R35 | -0.00 | -0.00 | -0.01 | 0.01 | 0.01 | -0.01 | -0.03 |
| SCL90R36 | -0.04 | -0.05 | 0.01 | 0.03 | -0.00 | -0.06 | -0.03 |
| SCL90R37 | -0.03 | -0.05 | -0.01 | 0.04 | -0.04 | -0.04 | -0.03 |
| SCL90R38 | -0.04 | -0.08* | 0.03 | -0.00 | 0.01 | -0.05 | -0.01 |
| SCL90R39 | -0.01 | -0.04 | 0.00 | 0.03 | -0.02 | -0.02 | -0.01 |
| SCL90R40 | -0.02 | -0.05 | 0.03 | 0.04 | -0.02 | -0.00 | 0.00 |
| SCL90R41 | -0.03 | -0.06 | 0.01 | 0.06 | -0.06 | -0.06 | -0.02 |
| SCL90R42 | 0.03 | -0.01 | 0.01 | 0.02 | 0.02 | 0.01 | -0.01 |
| SCL90R43 | -0.02 | -0.05 | 0.00 | 0.02 | -0.01 | -0.03 | -0.02 |
| SCL90R44 | -0.01 | -0.03 | 0.02 | 0.05 | -0.02 | -0.02 | -0.00 |
| SCL90R45 | 0.02 | -0.02 | 0.01 | 0.01 | -0.02 | 0.01 | 0.01 |
| SCL90R46 | -0.02 | -0.03 | 0.02 | 0.04 | -0.04 | -0.02 | 0.02 |
| SCL90R47 | -0.05 | -0.09** | 0.03 | 0.01 | -0.01 | -0.03 | -0.01 |
| SCL90R48 | -0.01 | -0.06 | -0.02 | -0.01 | -0.02 | -0.03 | -0.02 |
| SCL90R49 | -0.01 | -0.01 | 0.00 | 0.02 | 0.03 | -0.02 | -0.03 |
| SCL90R50 | -0.03 | -0.08* | -0.01 | 0.03 | -0.02 | -0.03 | -0.01 |
| SCL90R51 | -0.04 | -0.06 | -0.00 | 0.01 | -0.05 | -0.05 | -0.03 |
| SCL90R52 | 0.02 | -0.04 | 0.03 | 0.01 | 0.03 | -0.03 | -0.00 |
| SCL90R53 | -0.00 | -0.05 | 0.01 | 0.05 | -0.04 | -0.01 | -0.04 |
| SCL90R54 | -0.06 | -0.06 | -0.03 | 0.03 | -0.06 | -0.05 | -0.03 |
| SCL90R55 | -0.01 | -0.03 | -0.01 | 0.05 | -0.02 | -0.05 | -0.00 |
| SCL90R56 | 0.00 | -0.06 | -0.01 | 0.02 | -0.02 | -0.05 | -0.04 |
| SCL90R57 | -0.01 | -0.07* | 0.01 | 0.03 | -0.01 | -0.05 | -0.00 |
| SCL90R58 | 0.00 | -0.03 | -0.01 | 0.01 | 0.01 | -0.04 | -0.01 |
| SCL90R59 | -0.04 | -0.08* | 0.00 | 0.04 | -0.06* | -0.04 | -0.02 |
| SCL90R60 | 0.01 | -0.02 | 0.00 | 0.02 | -0.00 | -0.02 | -0.01 |
| SCL90R61 | -0.03 | -0.05 | 0.02 | 0.04 | -0.05 | -0.02 | 0.01 |
| SCL90R62 | -0.03 | -0.03 | -0.02 | 0.02 | 0.02 | -0.03 | -0.01 |
| SCL90R63 | -0.01 | -0.02 | -0.04 | -0.04 | -0.02 | -0.02 | -0.08* |
| SCL90R64 | -0.02 | -0.04 | 0.02 | 0.05 | 0.01 | -0.04 | -0.00 |
| SCL90R65 | 0.00 | -0.01 | 0.01 | 0.02 | -0.02 | -0.02 | 0.01 |
| SCL90R66 | -0.01 | -0.02 | 0.02 | 0.07* | -0.01 | -0.03 | -0.00 |
| SCL90R67 | 0.00 | -0.03 | -0.01 | -0.02 | -0.02 | 0.03 | -0.05 |
| SCL90R68 | -0.04 | -0.05 | -0.04 | 0.02 | -0.01 | -0.03 | -0.02 |
| SCL90R69 | -0.05 | -0.06 | -0.01 | 0.03 | -0.04 | -0.06 | -0.03 |
| SCL90R70 | -0.03 | -0.09** | -0.01 | 0.02 | -0.02 | -0.02 | -0.03 |
| SCL90R71 | -0.05 | -0.08* | -0.03 | 0.06 | -0.04 | -0.07* | -0.02 |
| SCL90R72 | -0.05 | -0.07* | 0.01 | 0.05 | -0.03 | -0.06 | -0.02 |
| SCL90R73 | -0.03 | -0.06* | 0.02 | -0.00 | -0.01 | -0.00 | -0.01 |
| SCL90R74 | 0.02 | -0.02 | -0.02 | -0.00 | 0.01 | -0.04 | -0.06 |
| SCL90R75 | -0.02 | -0.04 | -0.00 | 0.01 | -0.03 | -0.09** | -0.04 |
| SCL90R76 | -0.01 | -0.05 | -0.03 | -0.01 | -0.01 | -0.04 | -0.06 |
| SCL90R77 | -0.04 | -0.06 | -0.01 | 0.05 | -0.03 | -0.05 | -0.04 |
| SCL90R78 | -0.04 | -0.05 | 0.01 | 0.03 | -0.02 | -0.02 | -0.00 |
| SCL90R79 | -0.06 | -0.08* | -0.00 | 0.03 | -0.05 | -0.07* | -0.03 |
| SCL90R80 | -0.05 | -0.07* | -0.02 | 0.04 | -0.01 | -0.04 | -0.05 |
| SCL90R81 | 0.01 | -0.07* | 0.02 | 0.02 | 0.00 | -0.03 | -0.02 |
| SCL90R82 | -0.02 | -0.03 | 0.03 | 0.01 | -0.00 | -0.02 | 0.01 |
| SCL90R83 | -0.01 | -0.06 | 0.01 | 0.02 | -0.01 | -0.05 | -0.03 |
| SCL90R84 | -0.03 | -0.07* | -0.02 | 0.02 | -0.05 | -0.09** | -0.01 |
| SCL90R85 | -0.02 | -0.05 | -0.03 | -0.00 | 0.03 | -0.03 | -0.04 |
| SCL90R86 | -0.05 | -0.07* | 0.01 | 0.03 | -0.05 | -0.07* | -0.05 |
| SCL90R87 | -0.04 | -0.06 | 0.00 | 0.02 | 0.00 | -0.06 | -0.02 |
| SCL90R88 | -0.05 | -0.06 | -0.02 | 0.06* | -0.03 | -0.05 | -0.01 |
| SCL90R89 | -0.07* | -0.06 | 0.01 | 0.04 | -0.02 | -0.05 | -0.05 |
| SCL90R90 | -0.03 | -0.08* | 0.01 | 0.02 | -0.01 | -0.04 | -0.02 |



*Note.* Spearman partial correlations between raw within-network FC scores and the 90 SCL-90-R items, adjusted for age, sex, site, FD, DVARS, and number of scrubbed volumes. Asterisks indicate FDR-corrected P-values across all network-item pairs (*$p_{FDR} < .05$; ** $p_{FDR} < .01$; *** $p_{FDR} < .001$).

**eFigure12.** *Effect Sizes of Group Differences for Deviation Scores and Raw FC*

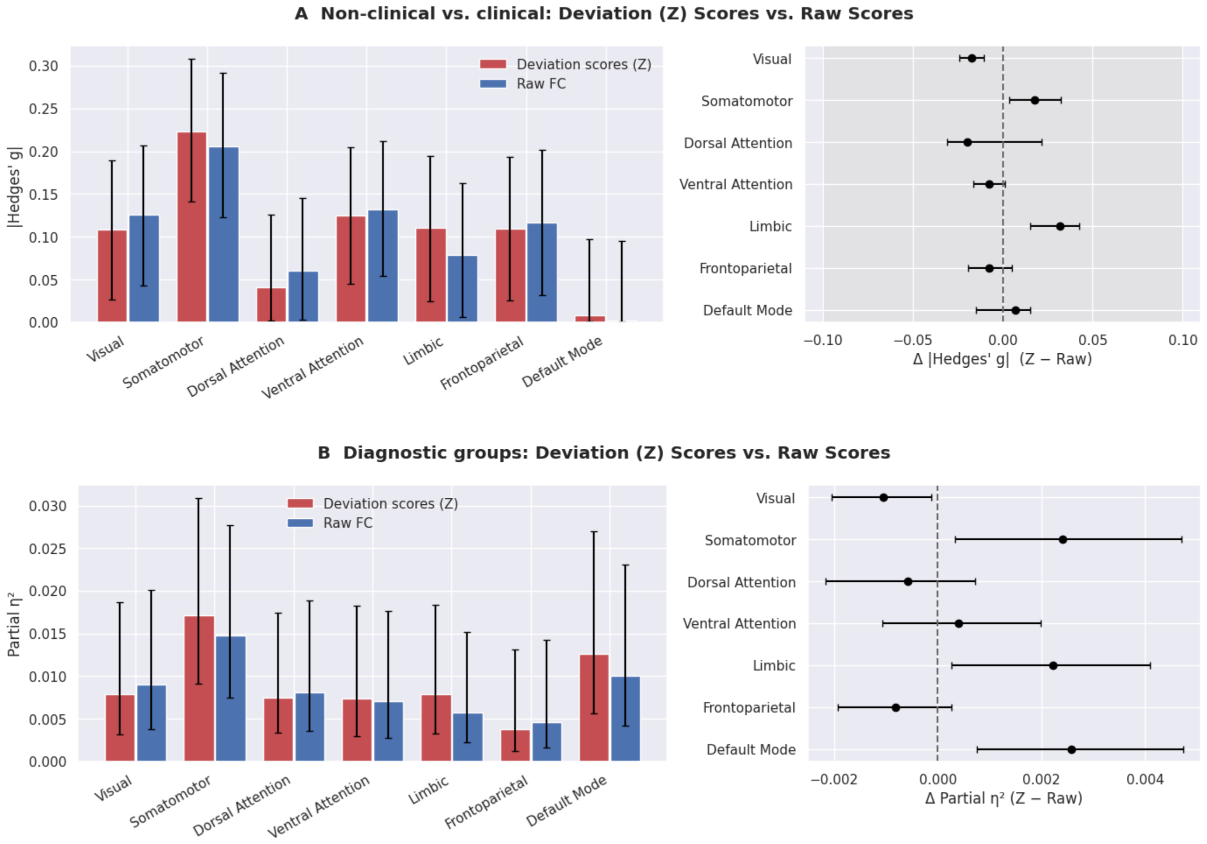



*Note.* A, Absolute Hedges’ g for non-clinical vs clinical individuals (left) and paired difference, deviation minus raw (right). B, Partial $\eta^2$ for diagnostic group (left) and paired difference (right). Error bars indicate 95% bootstrap CIs (5000 resamples). Dashed lines mark no difference.

**eFigure13.** *Associations of Deviation Scores vs. Raw Within-network FC Scores*

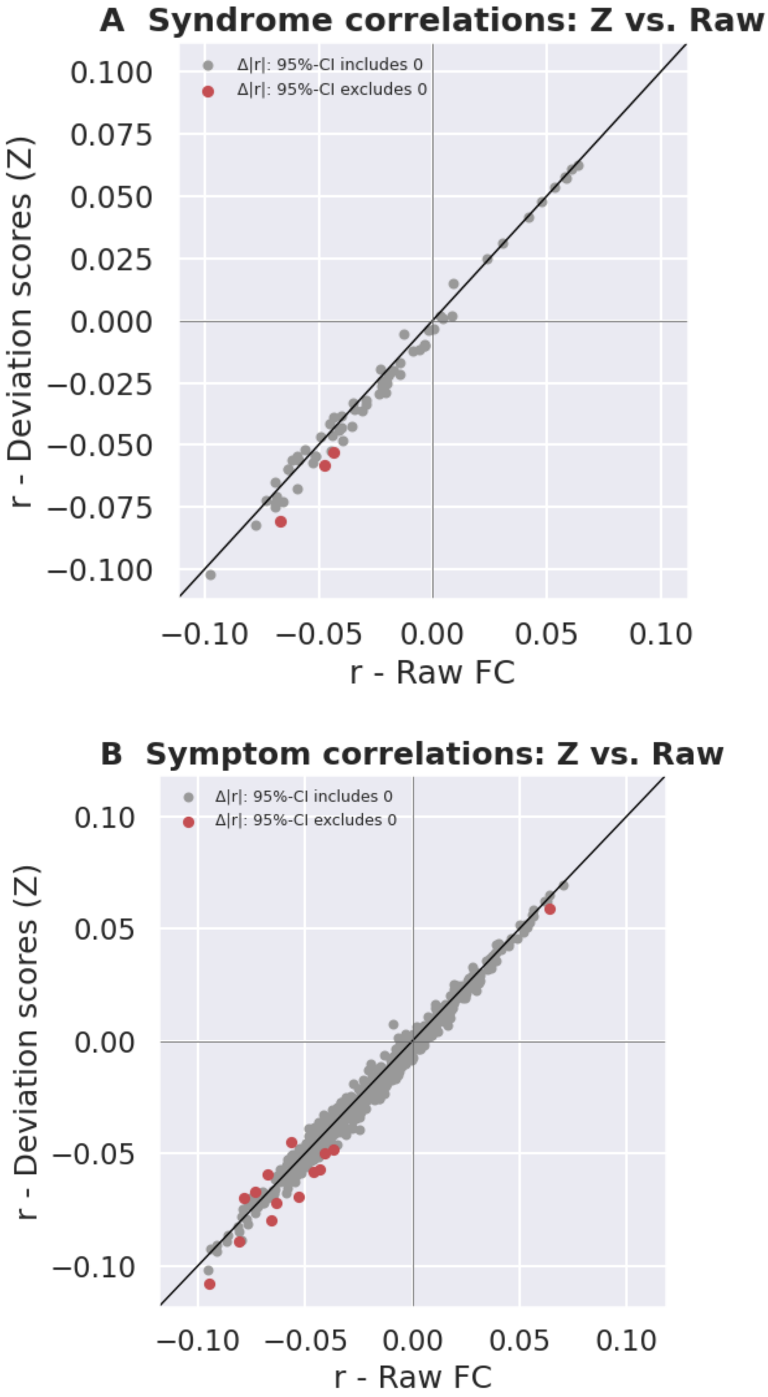


*Note.* A, Syndrome level (70 network-scale pairs). B, Item level (630 network-item pairs). Each point shows the partial correlation for raw FC (x-axis) and deviation scores (y-axis); the diagonal indicates equality. Red points mark pairs whose 95% bootstrap CI (2000 resamples) for the difference in absolute correlation excluded 0.

**eFigure 14.** *Syndrome Associations Additionally Adjusted for Intracranial Volume*

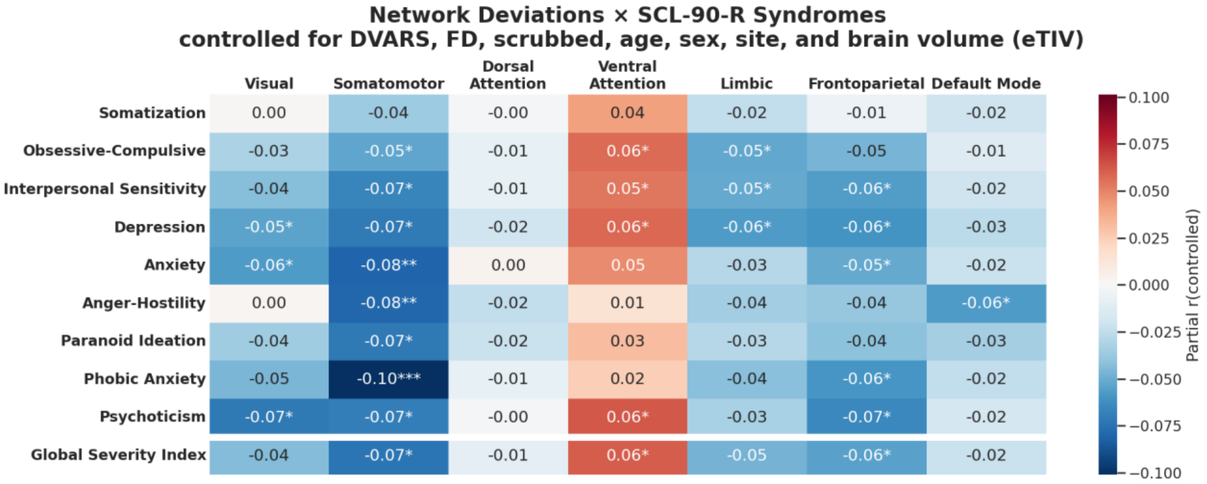



| | Visual | Somatomotor | Dorsal Attention | Ventral Attention | Limbic | Frontoparietal | Default Mode |
|---|---|---|---|---|---|---|---|
| Somatization | 0.00 | -0.04 | -0.00 | 0.04 | -0.02 | -0.01 | -0.02 |
| Obsessive-Compulsive | -0.03 | -0.05* | -0.01 | 0.06* | -0.05* | -0.05 | -0.01 |
| Interpersonal Sensitivity | -0.04 | -0.07* | -0.01 | 0.05* | -0.05* | -0.06* | -0.02 |
| Depression | -0.05* | -0.07* | -0.02 | 0.06* | -0.06* | -0.06* | -0.03 |
| Anxiety | -0.06* | -0.08** | 0.00 | 0.05 | -0.03 | -0.05* | -0.02 |
| Anger-Hostility | 0.00 | -0.08** | -0.02 | 0.01 | -0.04 | -0.04 | -0.06* |
| Paranoid Ideation | -0.04 | -0.07* | -0.02 | 0.03 | -0.03 | -0.04 | -0.03 |
| Phobic Anxiety | -0.05 | -0.10*** | -0.01 | 0.02 | -0.04 | -0.06* | -0.02 |
| Psychoticism | -0.07* | -0.07* | -0.00 | 0.06* | -0.03 | -0.07* | -0.02 |
| Global Severity Index | -0.04 | -0.07* | -0.01 | 0.06* | -0.05 | -0.06* | -0.02 |



**Note.** Heatmap of Spearman partial correlation coefficients between network deviation scores and SCL-90-R syndrome scales, controlling for age, sex, site, FD, DVARS, number of scrubbed volumes, and estimated total intracranial volume (eTIV); Reported p-values are globally FDR-corrected *(* $p_{FDR} < .05$, ** $p_{FDR} < .01$, *** $p_{FDR} < .001$*).

**eFigure 15.** *Network Deviation Scores by Medication Status in the Clinical Sample*

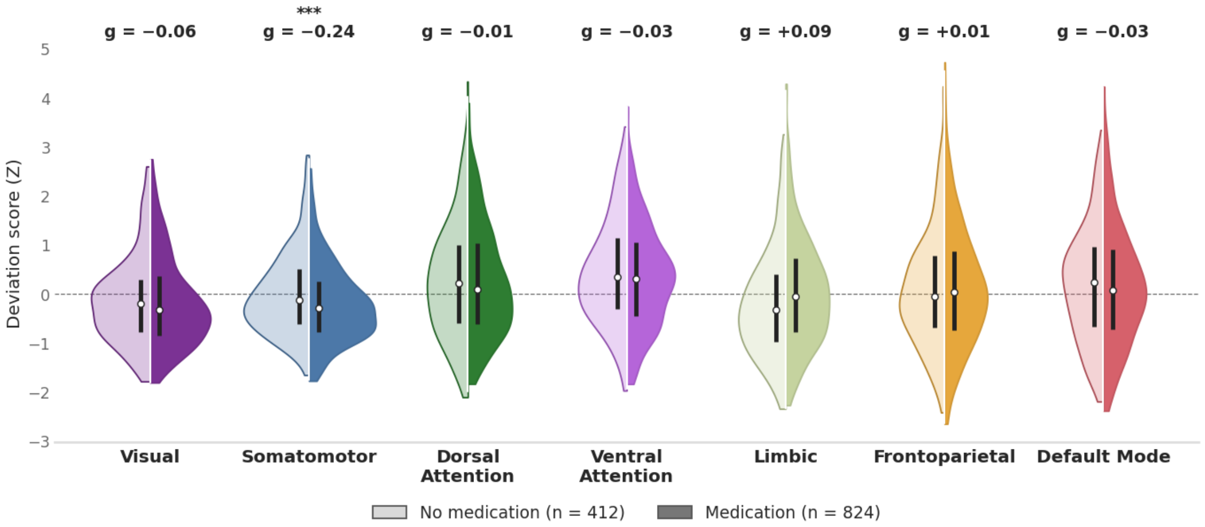



**Note.** Split violins show the distribution of deviation scores in each network for clinical individuals without medication (left, light; n = 412) and with medication (right; n = 824). Dots indicate medians and bars indicate interquartile ranges. Stars and effect sizes (Hedges’ g) are from covariate-adjusted linear regression of deviation scores on medication status, with false discovery rate correction across networks (* $p_{FDR} < .05$, ** $p_{FDR} < .01$, *** $p_{FDR} < .001$); positive g indicates higher deviation scores in medicated individuals.
